# Intrinsic disorder in a nuclear receptor hinge permits control of oligomeric plasticity

**DOI:** 10.64898/2026.11.27.769764

**Authors:** Arumay Biswas, Elise M. Wang, Aysegul Ors, Mark R. Flory, Ian A. VanGordon, Diptomit Biswas, Valerie Ledford, Scott H. Medina, Hisham Mohammed, C. Denise Okafor

**Affiliations:** Department of Chemistry, The Pennsylvania State University, University Park, PA, 16802, USA; Department of Biochemistry and Molecular Biology, The Pennsylvania State University, University Park, PA, 16802, USA; Cancer Early Detection Advanced Research Center, Knight Cancer Institute, Oregon Health & Science University, Portland, OR 97201, USA; Department of Biomedical Engineering, The Pennsylvania State University, University Park, PA, 16802, USA; Huck Institutes of the Life Sciences, The Pennsylvania State University, University Park, PA, 16802, USA; Columbia High School, Lake City, FL, 32025; Department of Molecular and Medical Genetics, Oregon Health & Science University, Portland, Oregon 97201, USA

## Abstract

The nuclear receptor hinge is a flexible, highly variable region that links folded domains within this family of transcription factors. Its disordered nature has made it difficult to gain structural information and as a result, the function of the hinge is poorly understood. Increasing evidence hints that despite its disordered nature, the hinge is a functional domain with critical roles in structure, dynamics and transcription. Here, we employ three complementary strategies to define the role of the farnesoid X receptor (FXR) hinge: complete deletion or substitution of the hinge to interrogate necessity and sequence specificity, sequential deletion of hinge segments within FXR to identify regional contributions, and biophysical characterization of individual segments to define their intrinsic properties independently from the full receptor. We integrated biophysical and biochemical characterization, cell-based functional assays, computational modeling and RIME-based proteomic profiling in our studies of these diverse constructs. Our investigations quickly establish that the hinge adopts distinct functions based on the oligomeric state of FXR, causing deletion of the hinge to be beneficial in the heterodimer but deleterious in the monomer. Further investigations reveal the hinge to be a dynamic modulator of FXR oligomeric states. Analysis of hinge segments permits the localization of specific hinge roles, including DNA binding and helix formation. We demonstrate that modifications to the hinge alter both the domain architecture and interactome of FXR. Taken together, this study establishes the hinge as a multifaceted regulator of nuclear receptor function.

## INTRODUCTION

The farnesoid X receptor (FXR, NR1H4) belongs to the nuclear receptor family, a class of ligand-regulated transcription factors that play critical roles in metabolism, development and reproduction(*1*). In response to bile acids, FXR regulates the transcription of genes that maintain bile acid homeostasis, by inhibiting bile acid production via a negative feedback loop, increasing bile acid excretion and controlling enterohepatic circulation (*2*). In addition, FXR plays important roles in glucose homeostasis and lipid metabolism, establishing the receptor as a master regulator of metabolism (*3*).

FXR functions by altering its structure and dynamics in response to bile acid binding, permitting interactions with specific DNA sequences and coregulator proteins which allow the receptor to execute a diverse range of transcriptional programs (*1*). This mechanism is conserved across the nuclear receptor family, all of which share a common multidomain architecture. Careful coordination between domains is required for proper physiological function. The N-terminal domain, although disordered, mediates interactions with coregulators, contains ligand-independent activation function and contacts the ligand binding domain (LBD) (*4*). The DNA binding domain (DBD) binds specific DNA sequences, termed FXR response elements (FXREs) that lie in the promoters of target genes (*5*). The LBD located on the C-terminus of FXR, houses the hydrophobic ligand binding pocket where bile acids bind. The DBD and LBD are connected by the hinge, a flexible interdomain linker whose role in transcriptional regulation is less defined, compared to other FXR domains.

We previously revealed a role for the hinge as a mediator of contact between the FXR DBD and LBD (*6*). Using multidomain FXR model, (DBD-hinge-LBD), we observed interdomain contact in molecular dynamics (MD) simulations that were mediated by salt bridges formed primarily between the hinge and LBD. Mammalian two hybrid (M2H) experiments showed that natural and synthetic FXR agonists induced contact between the domains, observed only in the presence of the hinge. These studies established an important role for the hinge in structural and dynamic allostery of FXR, as interdomain contact represents a plausible mechanism by which ligand-binding signals are communicated to the DBD.

Subsequently, we investigated the dynamics of the FXR-RXRα heterodimer, which represents the dominant, transcriptionally active form of FXR (*7*). In seeming contrast to our previous findings, our modeling studies of FXR-RXRα did not predict contact between DBD and LBD. Rather, the hinge was shown to undergo dynamic changes in length via transient helical formation, driving conformationally dynamic architectural arrangements in the FXR and RXR? domains. Dynamical network analysis predicted that the hinge facilitates allosteric communication between DBD and LBD in the context of the heterodimer. Simulations also identified a basic fragment within the hinge that bound DNA in all trajectories. These findings suggested multiple roles for the hinge that are potentially distinct between FXR monomer and heterodimer oligomeric forms.

Importantly, none of the previous studies investigated the role of the FXR hinge in transcription. Within the nuclear receptor superfamily, a handful of roles have been ascribed to the hinge, including DNA-binding, interactions with coregulators and being a hub for post-translational modifications, to name a few (*8–14*). With the growing evidence identifying the hinge as an active player in FXR conformational dynamics, we set out to define the roles of FXR’s disordered linker in transcription in this work.

We employed three complementary experimental strategies to interrogate the structural and functional roles of the hinge. In one approach, we completely deleted or replaced the hinge with a flexible linker, allowing an assessment both of whether this domain is required for function, and whether it operates in a sequence-specific manner. In a second approach, we made deletions of four segments spanning the complete hinge, allowing us to dissect contributions of these segments to FXR function. In our third approach, we synthesized and purified peptides corresponding to the four hinge segments, permitting an investigation of the intrinsic properties of these regions independently of the full-length receptor.

Modifications to the FXR hinge yielded opposing effects on transcription in wildtype and RXR? knocked-out HeLa cells, highlighting distinct roles for the hinge in the FXR-RXR? heterodimer and RXR?-independent FXR activity. We show that heterodimer formation is stifled by the FXR hinge, causing hinge deletion or substitution to be beneficial for the heterodimer but deleterious for RXR?-independent function. Molecular dynamics simulations and circular dichroism spectroscopy confirm that the hinge adopts a helical structure which may modulate its length, resulting in subtle but distinct behaviors in heterodimer versus monomer. We identify the hinge segment responsible for DNA binding and discover that both the domain architecture and FXR interactome are modified by loss of the hinge. Taken together, our findings reveal that the FXR hinge controls FXR function by modulating oligomerization and downstream transcriptional outcomes.

## RESULTS

### Deletion and substitutional analysis reveals distinct hinge-dependent and hinge-independent activity in FXR

We used the FXRα1 isoform for all our experiments. To understand the effect of the hinge on transactivation, we created two limiting hinge constructs: a deletion variant, FXR ΔHinge, by deleting hinge residues M197-R224 and a substitution variant, FXR HingeGS, by replacing M197-R224 with a flexible GS (glycine/serine) linker of the same length **(Fig. 1A)**. We tested the activity of these constructs in an IR-1 (inverted repeat 1) response element-driven luciferase reporter assay in HeLa cells. IR-1 is the consensus FXRE with the sequence 5’-AGGTCAnTGACCT-3’. RXRα was cotransfected with the FXR constructs and the cells were treated with RXR agonist 9-cis retinoic acid (9cRA) and different FXR agonists. Unexpectedly, in the presence of weaker FXR ligands lithocholic acid (LCA) and chenodeoxycholic acid (CDCA), we observed slightly higher activity in FXR ΔHinge compared to FXR WT **(Fig. 1B)**. This increase was more pronounced and statistically significant with potent FXR ligands obeticholic acid (OCA) and GW4064. Surprisingly, FXR HingeGS also showed higher activity than FXR WT **(Fig. 1B)**. We also observed this same result in HepG2 cells, confirming that this is not a cell line-specific effect **(Fig. S1)**. We used a western blot to confirm that expression levels were the same across all receptors, and the higher activity of FXR ΔHinge and FXR HingeGS did not result from increased expression **(Fig. 1C, Fig. S2)**. We also validated proper localization of the FXR constructs by immunofluorescence imaging, observing nuclear localization for all **(Fig. S3-S4)**. These results support two conflicting ideas: first, loss of the hinge is not deleterious for FXR function, and second, the disordered domain possesses sequence-specific functionalities that are altered when the native sequence is mutated.

**Figure 1:**
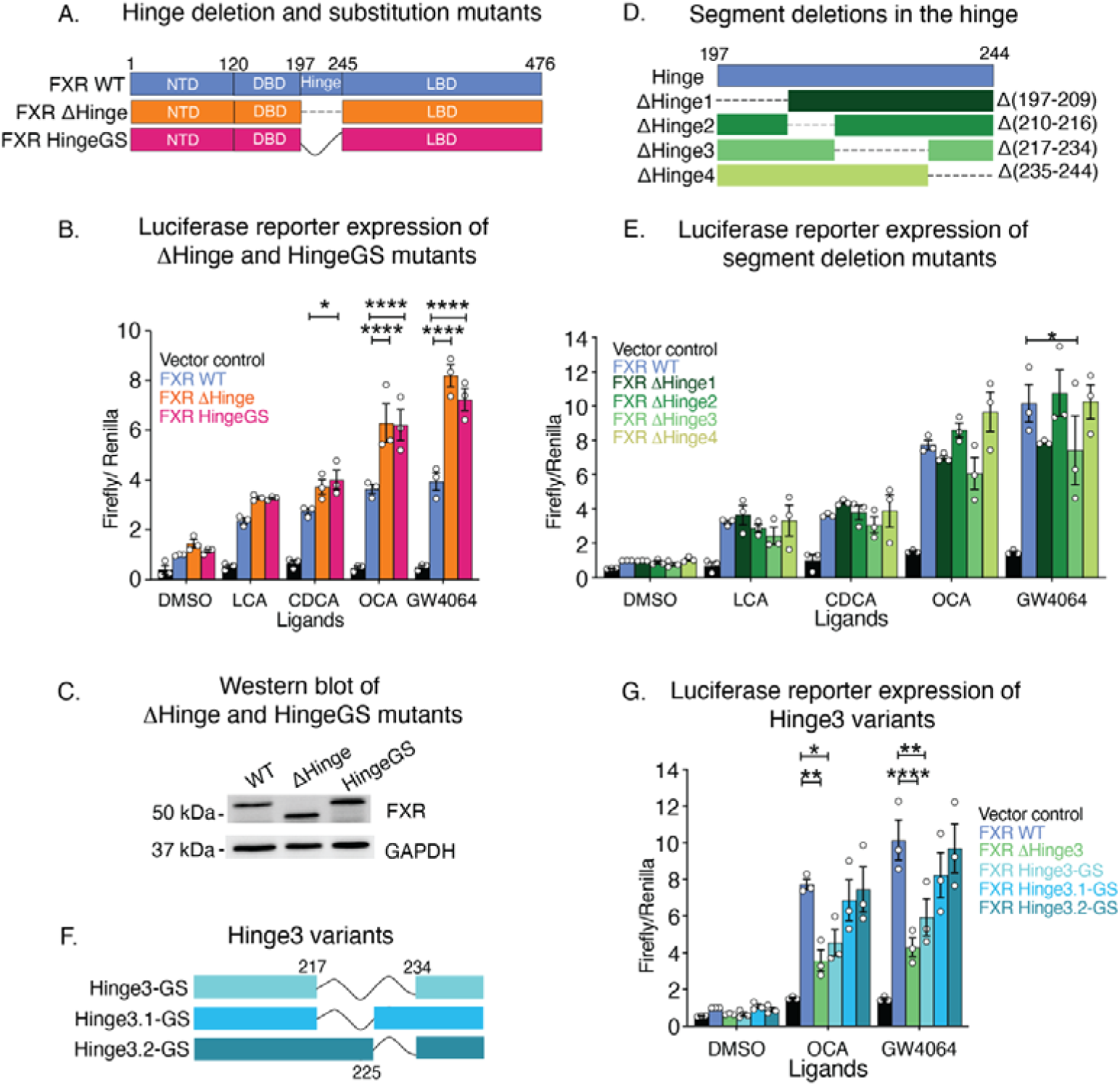
Deletion and substitutional analyses of FXR hinge. **(A)** The domain architecture of wildtype FXR has the N-terminal domain (NTD) followed by the DNA-binding domain (DBD), hinge and ligand-binding domain (LBD). FXR ΔHinge has residues 197-244 deleted and FXR HingeGS has 197-244 replaced by (GGGGS)_9_GGS **(B)** Luciferase reporter activity of FXR ΔHinge and HingeGS at an IR-1 response element. **(C)** Western blot of FXR WT (54.8 kDa), ΔHinge (49.3 kDa), FXR HingeGS (52.3 kDa), GAPDH (36 kDa) in HeLa cells. **(D)** Four segments Hinge1, Hinge2, Hinge3, Hinge4 spanning the entire hinge were deleted. **(E)** Luciferase reporter activity of FXR ΔHinge1, ΔHinge2, ΔHinge3, ΔHinge4 at an IR-1 response element. **(F)** The Hinge3 region (217–234) was replaced by (GGGGS)3GGG to make Hinge3-GS. Hinge3.1-GS has 217-225 replaced by GGGGSGGGG and Hinge3.2-GS has 226-234 replaced by SGGGGSGGG. **(G)** Luciferase reporter activity of FXR ΔHinge3, Hinge3-GS, Hinge3.1-GS, Hinge3.2-GS at an IR-1 response element. For luciferase reporter assays, firefly/renilla luciferase signals are reported by normalizing all values to the FXR WT-DMSO condition. RXR was cotransfected with FXR. Ligand concentrations LCA/CDCA:100 μM, OCA/GW4064/9cRA: 10 μM. Data points represent 3 independent biological replicates that are the average of 3-4 technical replicates each. Error bar: SEM. Statistical analysis: 2-way ANOVA followed by a Dunnett’s post-hoc test **** p<0.0001, *** p<0.001, ** p<0.01, * p<0.05, ns p>0.05. If significance is not indicated between WT and mutants, then the difference is not significant.

To isolate functionally relevant regions in the hinge, we made four deletions spanning the complete hinge, expecting that one or more segments would show an increase over FXR WT **(Fig. 1D)**. Rather, only decreases in activity were observed in these constructs **(Fig. 1E)**. In cells treated with OCA or GW4064, FXR ΔHinge3 showed a significant decrease in transactivation compared to FXR WT, while ΔHinge1 showed a visible but non-significant decrease. The decrease in ΔHinge3 persisted when the segment was replaced with a Gly-Ser linker (FXR Hinge3-GS), suggesting that Hinge3 houses sequence-specific function **(Fig. 1F-G)**. To identify the critical residues, we divided Hinge3 into two sub-segments and individually replaced each with Gly-Ser linkers of the same length. The activity of both Hinge3.1-GS and Hinge3.2-GS returned to nearly FXR WT levels, failing to implicate either sub-segment in the loss of activity. Rather, reverting more of the hinge to the WT residues appeared to drive the receptor to WT-like activity.

Taken together, these mixed results point toward differing mechanisms of FXR-RXR? transcription depending on the hinge. When the majority of the hinge is present, sequence-specific activities are impaired by substitutions or deletions of segments. In contrast, the absence or complete substitution of the hinge triggers a distinct transcriptional mechanism in FXR, evidenced by the gain of function observed in our studies.

### Hinge deletions alter domain architecture while preserving heterodimer interface

Luciferase assays showed that both FXR ΔHinge, and FXR HingeGS form transcriptionally active complexes with RXR?. To investigate their quaternary arrangements, we built AlphaFold3 models of both, along with WT FXR **(Fig S5)**. All structures were constructed as heterodimers with RXR?, bound to a 25-base pair DNA duplex containing an IR-1 response element. While the models maintained the expected heterodimerization interfaces between the respective LBDs and DBDs, the quaternary arrangement predicted by AlphaFold3 was different across the complexes. When models are aligned by the DNA/DBD as shown (**Fig. 2A**, RXR? not visualized), the LBD of the FXR ΔHinge complex is oriented differently than the hinge-containing complexes. To explore and compare the conformational dynamics of the three complexes, we obtained two replicates of 500-ns accelerated molecular dynamics (aMD) trajectories for each. Accelerated MD enabled the complexes to explore a vast energy landscape and a diverse conformational space that would otherwise be difficult to sample with conventional MD.

**Figure 2:**
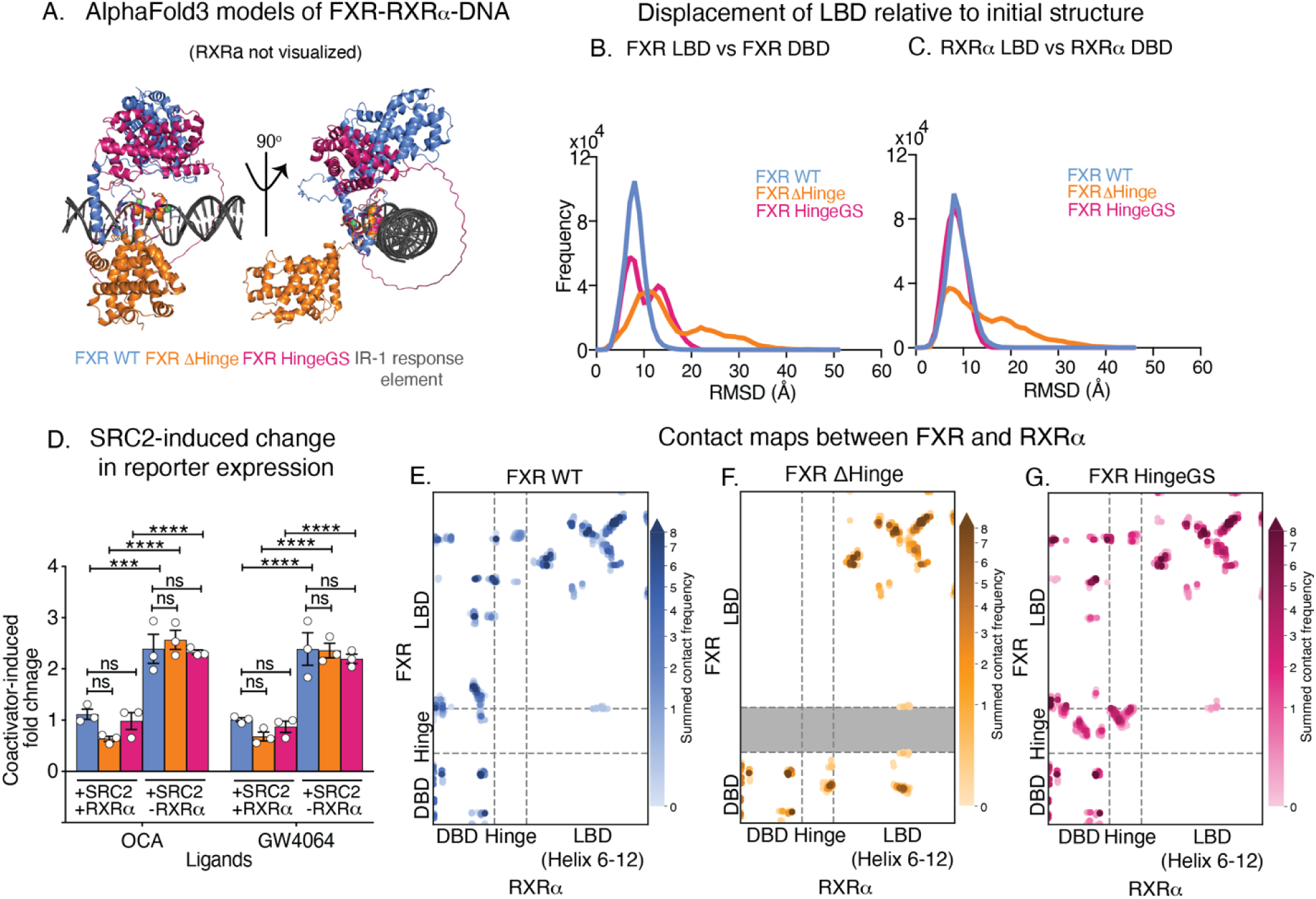
Effect of hinge on domain arrangement and heterodimer interface. **(A)** AlphaFold3 models of FXR WT, ΔHinge and HingeGS heterodimers with RXR?; NTDs and RXR? is not shown here. Refer to **Fig. S5** for full models. The displacement of the LBD relative to the DBD was measured by aligning only the DBD across all MD simulation frames and calculating the LBD’s RMSD from its initial structure: **(B)** FXR LBD RMSD in heterodimer complexes and **(C)** RXR? LBD RMSD in heterodimer complexes. The structure corresponding to the peaks are shown in **Fig. S6-S7**. **(D)** Luciferase reporter assay to evaluate activation by SRC2 coactivator. Data represents the fold change in luminescence relative to the respective coactivator-absent condition. The experiment was performed in the presence and absence of RXR? at an IR-1 response element. Ligand concentrations OCA/GW4064/9cRA: 10 μM. Data points represent 3 independent biological replicates that are the average of 3-4 technical replicates each. Error bar: SEM. Statistical analysis: 2-way ANOVA followed by a Tukey’s post-hoc test **** p<0.0001, *** p<0.001, ** p<0.01, * p<0.05, ns p>0.05. Contact map showing contacts between FXR and RXR in **(E)** FXR WT **(F)** FXR ΔHinge **(G)** FXR HingeGS. For RXR? LBD, only contacts with Helices 6-12 are shown because Helices 1-5 do not make any contacts with FXR.

We performed an RMSD analysis to assess how much the LBDs diverge during the simulation from their starting conformations. For each monomer, the DBD was fixed and RMSD of the LBD was measured, informing on the internal conformational changes, rotation and translation of the domain. While RMSD of FXR WT LBD is unimodal, consistent with a single conformation that persists through the simulation, FXR HingeGS and ΔHinge show heterogeneity with higher RMSDs **(Fig. 2B**). Thus, hinge loss or modification alters FXR LBD motions. In calculations for the RXR? LBD, unimodal peaks were observed in WT and HingeGS complexes, while FXR ΔHinge displayed a broad tail, indicating that loss of the FXR hinge has broader consequences for heterodimer architecture, affecting motions of both FXR and RXR? **(Fig. 2C)**.

As differences were observed in quaternary arrangements of the heterodimer constructs, we used a luciferase reporter assay to ask whether their functional interactions with a coregulator are altered. Steroid receptor coactivator 2 (SRC2) was co-transfected with FXR constructs and RXRα, and unexpectedly, no increase in luminescence was observed in any construct upon adding SRC2 (**Fig. 2D**). The absence of an effect even in the FXR WT complex indicated that the FXR-RXR? heterodimer is not potentiated by SRC2 in our assay. We repeated the assay without RXR?, which yielded fold changes of ∼2.2-2.5 for all constructs. The absence of any significant difference between WT and mutants suggests that the FXR hinge may not directly be involved in SRC2 interactions. However, the assay hints that the heterodimer form of FXR interacts differently with coregulators compared to RXR?-independent FXR.

To assess how heterodimerization is affected by hinge modifications, we analyzed contacts between FXR and RXR? **(Fig 2E-G)**. Briefly, residue-residue contacts were defined by all pairs of heavy atoms from each residue within 4.5 Å. For each residue pair, contact frequency was calculated by summing the fraction of simulation time all atom pairs in both residues satisfied the criteria (refer to Materials and Methods). Expected DBD-DBD and LBD-LBD contacts are maintained across all complexes, indicating that hinge modifications do not disrupt dimer interfaces. However, cross-domain contacts are different, as observed contacts between FXR LBD and RXR? DBD in the hinge-containing constructs are absent in FXR ΔHinge. In contrast, FXR ΔHinge displays RXR? LBD-FXR DBD contacts that are missing in FXR WT and HingeGS. Thus, we sought to further investigate the effect of the hinge on heterodimerization.

### Substituted and deleted FXR hinge variants enhance dimerization with RXR?

To quantify the interaction between FXR and RXR? and determine if modifications to the hinge affect it, we employed a mammalian two-hybrid assay. FXR WT, FXR ΔHinge, FXR HingeGS were fused to the Gal4 DNA binding domain and RXR? was fused to a VP16 activation domain **(Fig. 3A)**. Interaction was measured by reading the luciferase expression driven by a Gal4-UAS response element. An increase in luminescence was observed when RXR? was added to FXR WT in the absence of FXR agonist (DMSO condition), confirming the interaction between both receptors **(Fig. 3B)**. The increase was significantly higher when RXR? was added to FXR ΔHinge and FXR HingeGS, indicating that the mutant receptors exhibit more efficient dimerization. The same trend is observed in the presence of FXR agonists OCA and GW4064. We also conducted a rapid immunoprecipitation mass spectrometry (RIME) experiment to ensure RXR? associates with the FXR constructs (**Fig. 3C**). While there were no significant differences in the label-free quantification (LFQ) intensities for the FXR bait, indicating similar levels of pulldown across the samples, RXR? was detected at a slightly higher level for ΔHinge and significantly higher in HingeGS compared to the WT, consistent with the mammalian two-hybrid assay.

**Figure 3.**
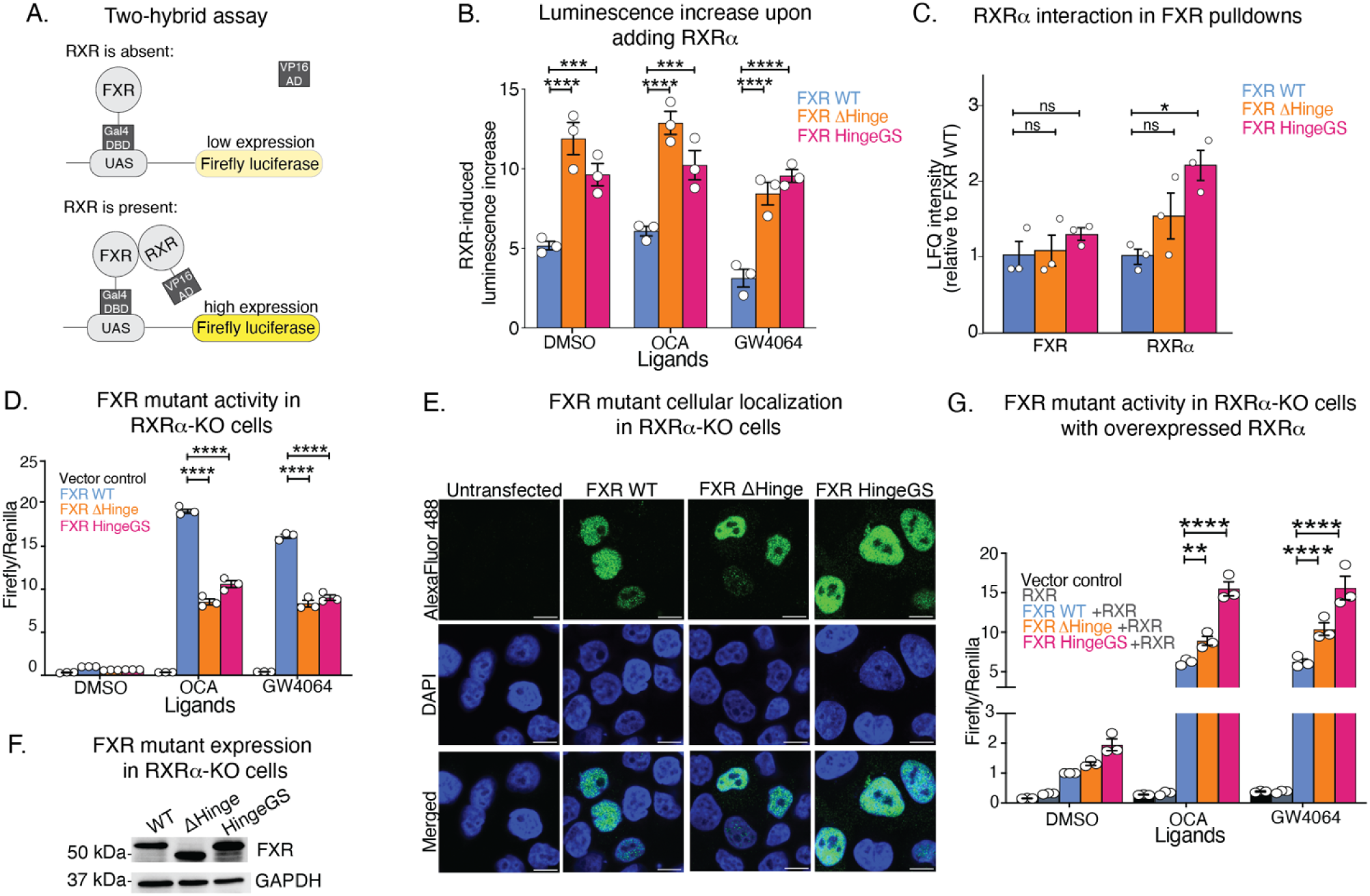
Removing or substituting the FXR hinge increases heterodimerization with RXR?. **(A)** Mammalian two-hybrid assay to test heterodimerization. FXR is fused to Gal4 DBD and RXR? is fused to VP16 activation domain. If the two fusions interact at the Gal4 UAS response element, the firefly luciferase reporter signal enhances. **(B)** Two-hybrid reporter assay using the FXR constructs and RXR?. Each bar represents the difference between firefly/renilla luciferase signals before and after the addition of VP16-RXR? and 9cRA. **(C)** Rapid immunoprecipitation mass spectrometry (RIME) measurements showing pulldowns using FXR (WT and mutants) as bait. All baits are pulled down at similar levels. RXR? is pulled down more in the mutants compared to in the WT. **(D)** Luciferase reporter assay of FXR WT, ΔHinge and HingeGS in RXR? KO cells. **(E)** Western blot of FXR WT (54.8 kDa), ΔHinge (49.3 kDa), FXR HingeGS (52.3 kDa), GAPDH (36 kDa) in HeLa RXR?-KO cells. **(F)** Immunofluorescence imaging showing localization of the FXR constructs in HeLa RXR?-KO cells. AlexaFluor488: FXR, DAPI: nucleus, objective: 63x oil, scale bar 10 mm. **(G)** Luciferase reporter assay of RXR? alone, and FXR WT, ΔHinge and HingeGS with RXR? overexpressed in RXR?-KO cells. For typical luciferase reporter assays, firefly/renilla luciferase signals are reported by normalizing all values to the FXR WT-DMSO condition. Ligand concentrations OCA/GW4064: 10mM. Data points represent 3 independent biological replicates that are the average of 3-4 technical replicates each. Error bar: SEM. Statistical analysis: 2-way ANOVA followed by a Dunnett’s post-hoc test **** p<0.0001, *** p<0.001, ** p<0.01, * p<0.05, ns p>0.05. If significance is not indicated between WT and mutants, then the difference is not significant.

We hypothesized that the increased transcriptional activity of the hinge-modified constructs (**Fig. 1B)** is related to their enhanced heterodimerization with RXR?. To test this hypothesis, we measured FXR transcriptional activity in the absence of RXR? using a luciferase reporter assay in an RXR? knockout HeLa cell line (RXR?-KO). In contrast to our observations in wildtype HeLa cells, the activity of both FXR ΔHinge and FXR HingeGS were significantly decreased compared to FXR WT **(Fig. 3D)**. This result indicates that when heterodimerization is not an option, the RXR?-independent activity of FXR relies on specific hinge amino acids for full function. Western blot images confirmed that the receptor expression remained consistent in RXR?-KO cells **(Fig. 3E, S8)**. To ensure that the decrease in activity was not a result of impaired nuclear translocation, we used immunofluorescence imaging to confirm that all receptor constructs exhibited complete nuclear localization **(Fig. 3F, S9)**. Finally, we repeated the luciferase assay in RXR?-KO cells with overexpression of RXR?, to ask if the presence of the dimer partner would restore the phenotype observed in wildtype HeLa cells. Higher increases in transcription were observed in both FXR ΔHinge and FXR HingeGS compared to WT FXR, supporting enhanced dimer formation in the mutants as the origin of increased transcription **(Fig. 3G).** Combined, these results strongly support differing roles for the hinge in the FXR-RXR? heterodimer versus in the absence of RXR?.

### FXR hinge displays oligomer-specific dynamics

We have established that the FXR hinge plays unique roles in the presence and absence of RXR?. To compare the behavior of the flexible domain in these two conditions, we must first establish architectural differences. The FXR-RXR? heterodimer adopts a ‘compact’ state, where a dimer interface exists between both LBDs and DBDs **(Fig. 4A).** In the absence of RXR?, FXR binds DNA as a monomer or homodimer. Monomeric models of FXR were generated using AlphaFold3 **(Fig. 4B, S10)**. The homodimer adopts an ‘extended’ conformation, as we described in our previous work, where a dimer interface is present on the DBDs and the LBDs are flipped outward on opposite sides of the DNA **(Fig. 4C)** (*15*). Importantly, the hinge and LBDs of the two FXR monomers do not interact within the homodimer, conferring monomeric behavior to these domains. Thus, we have chosen to use the DNA-bound FXR monomer as our model to investigate the FXR hinge in the absence of RXR?. To characterize the dynamic behavior of the flexible domain in RXR?-present and RXR?-absent conditions, we obtained parallel aMD trajectories for the DNA-bound WT and hinge modified constructs in monomeric form.

**Figure 4.**
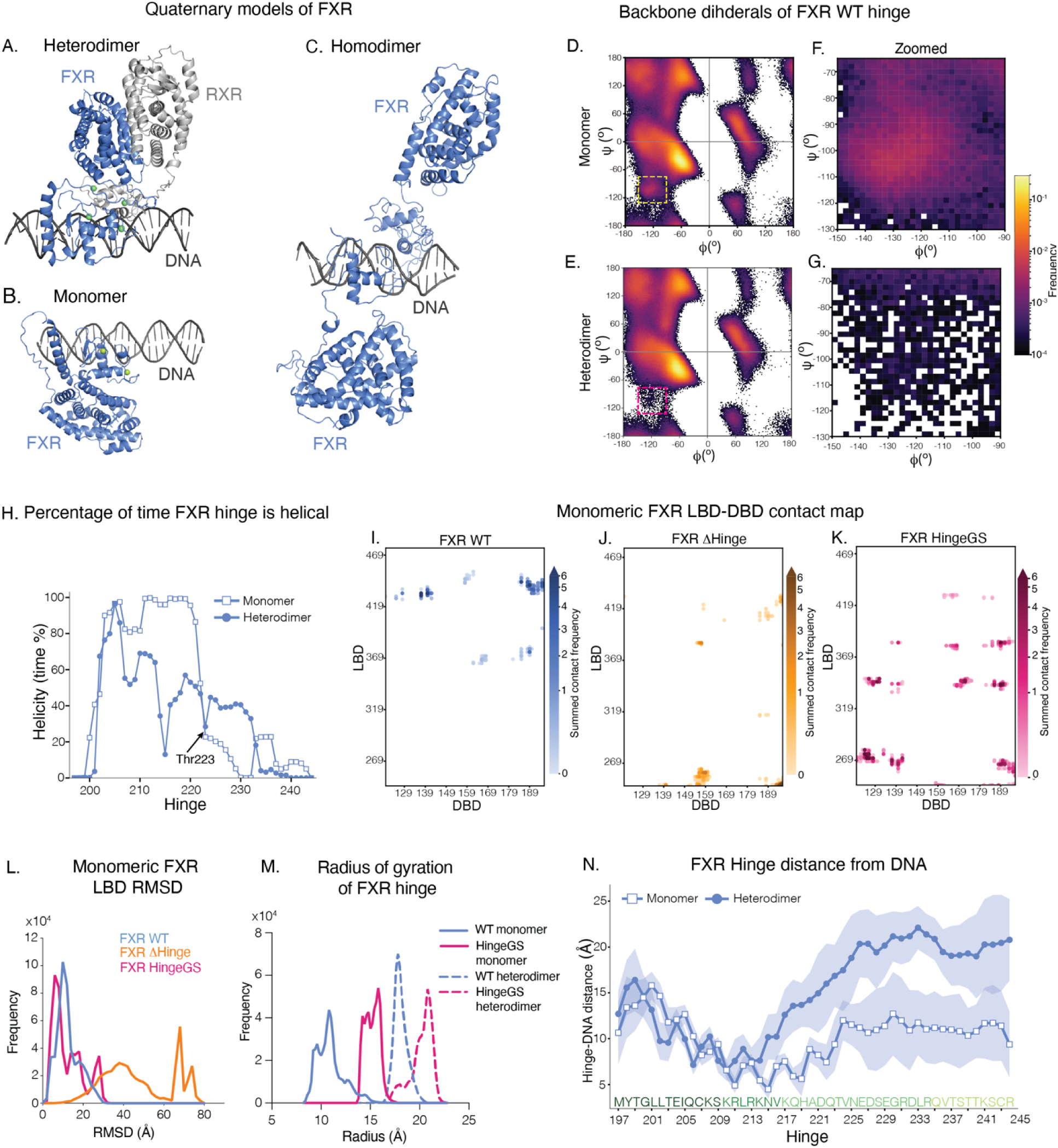
The FXR hinge imparts distinct dynamics across complexes. AlphaFold3 models of **(A)** FXR heterodimer with RXR and of **(B)** FXR monomer. **(C)** FXR homodimer model built from the SAXS envelope reported in our previous study (*15*). Ramachandran plots showing the backbone dihedral angles for FXR WT hinge in **(D)** monomer and **(E)** heterodimer. The differences between the two plots are demarcated with the dashed boxes and magnified for the **(F)** monomer and **(G)** heterodimer. **(H)** Secondary structure analysis showing the fraction of simulation time the hinge residues adopt an alpha helix. Thr223 marks the boundary beyond which the hinge in monomeric FXR drastically loses its helical character, while in the heterodimer, the hinge still forms a helix. The LBD-DBD contact maps show unique contacts in **(I)** FXR WT **(J)** FXR ΔHinge **(K)** FXR HingeGS. **(L)** The displacement of the FXR LBD relative to the DBD was measured by aligning only the DBD across all MD simulation frames and calculating the LBD’s RMSD from its initial structure. The structure corresponding to the peaks are shown in **Fig. S15**. **(M)** Radius of gyration of the hinge FXR WT and HingeGS hinge in monomer and heterodimer. **(N)** The shortest FXR WT Hinge-DNA distance calculated between alpha carbon of hinge residues and C5 atom in DNA sugar ring. The solid line represents the average over the simulation, and the shaded area represents ± 1 standard deviation.

We examined the conformations of both FXR WT and HingeGS, comparing between the monomer and heterodimer states. Analysis of the backbone dihedrals reveals that HingeGS is more conformationally flexible than WT hinge, as a broader range of angles are sampled (**Fig. S11**). This observation is consistent with the known conformational freedom of glycine. Almost no differences are observed between HingeGS in monomer or heterodimer states. Unexpectedly, not many differences are observed between WT hinges in corresponding monomer and heterodimer states, suggesting that only subtle differences distinguish the conformation of the hinge in the two oligomeric states (**Fig. 4D-E**). The largest differences in the WT hinges, however, were observed in the phi region −150° to −90° and psi region −130° to −65° (**Fig. 4F-G**). It was found that Thr223 was the most significant contributor in this region **(Fig. S12)**. When we calculated the dihedrals for Thr223 only, we again observed the same difference in that region between the monomeric and heterodimeric WT hinges, revealing a population shift from non-alpha helical dihedrals in monomer towards the alpha-helical dihedral basin in heterodimer **(Fig. S13)**. This means that Thr223 is more disordered in monomer but is more ordered in the heterodimer. Secondary structure analysis of the WT hinge further supported this observation (**Fig. 4H**). While the N-terminal half of the hinge adopts a helix throughout the simulation in the monomer, the helicity drops sharply beyond Thr223, making it more disordered. In the heterodimer, however, Thr223 is flanked by long-lived alpha helices and therefore shows more alpha-helical dihedrals as seen earlier. We also note that AlphaFold3 models predicted a helix in the FXR hinge. While partial (∼50% of time) helical content is observed in a larger portion (∼75%) of the heterodimer hinge, sustained, (100% of time) helical formation is observed in 50% of the monomer hinge.

We analyzed contact maps of the monomeric simulations to compare how DBD-LBD contacts are altered in the hinge modified constructs. The LBD in the ΔHinge construct also showed contacts with DBD that were distinct from WT contacts (**Fig. 4I-J**). The HingeGS permits a larger range of contacts between DBD and LBD compared to WT hinge, also consistent with higher flexibility (**Fig. 4K**). This finding was reflected in the RMSD analysis, where HingeGS shows more peaks than WT hinge, indicating that more conformations are sampled, and ΔHinge shows an even greater departure from the starting conformation (**Fig. 4L**). This dynamic analysis of monomeric FXR constructs suggests that deletion and substitution of the FXR hinge both reshape domain architecture. HingeGS also revealed a higher radius of gyration, indicating that it is less compact than WT hinge in both the monomer and heterodimer (**Fig. 4M**). Analysis of the end-to-end distance of the hinge also showed that the HingeGS termini are farther apart than WT hinge in the heterodimer but is much closer in the monomer **(Fig. S15)**.

Our previous computational work on FXR-RXR? heterodimer predicted that the hinge binds the minor groove of DNA (*7*). This observation was recapitulated in these studies in both monomer and heterodimer states, but with important differences. We previously predicted that the basic region 210-KRLRK-214 mediates DNA contact. While the same region approaches DNA in the present trajectories, closer DNA contact is observed in monomeric FXR compared to the heterodimer, with a longer fragment engaged (**Fig 4N, S16**). These distinctions emphasize the dynamic differences between the hinge in the two oligomeric contexts, which may explain observed functional properties.

### FXR hinge enhances DNA binding affinity, undergoes disordered-to-ordered transitions, and modulates the interactome of FXR

The MD simulations predicted several capabilities of the FXR hinge, including a role in DNA binding. To determine whether the hinge participates in DNA binding, we expressed and purified multidomain constructs (i.e. excluding the NTD) of FXR WT and FXR ΔHinge. Using fluorescence polarization (FP), we assessed binding affinity of the FXR constructs to a 6-FAM-labeled IR-1-containing sequence **(Fig. 5A)**. A K_d_ of 97±4 nM was obtained for FXR while FXR ΔHinge showed a K_d_ of 435±10 nM, a 4.5-fold reduction in affinity, confirming that the hinge indeed contributes to DNA binding. To understand the role of specific hinge regions in this activity, we synthesized peptides corresponding to the previously described Hinge1-4 segments **(Fig. 1D**). Using FP, we measured DNA binding of the four individual peptides **(Fig. 5B)**. As expected, Hinge2, containing the 210-KRLRK-214 fragment, bound to IR-1 DNA with a K_d_ of 693±158 nM. Surprisingly, Hinge4 also showed binding with weaker K_d_ 6.01±1.78 μM, likely due to its net +2 charge promoting electrostatic interactions with DNA.

**Figure 5.**
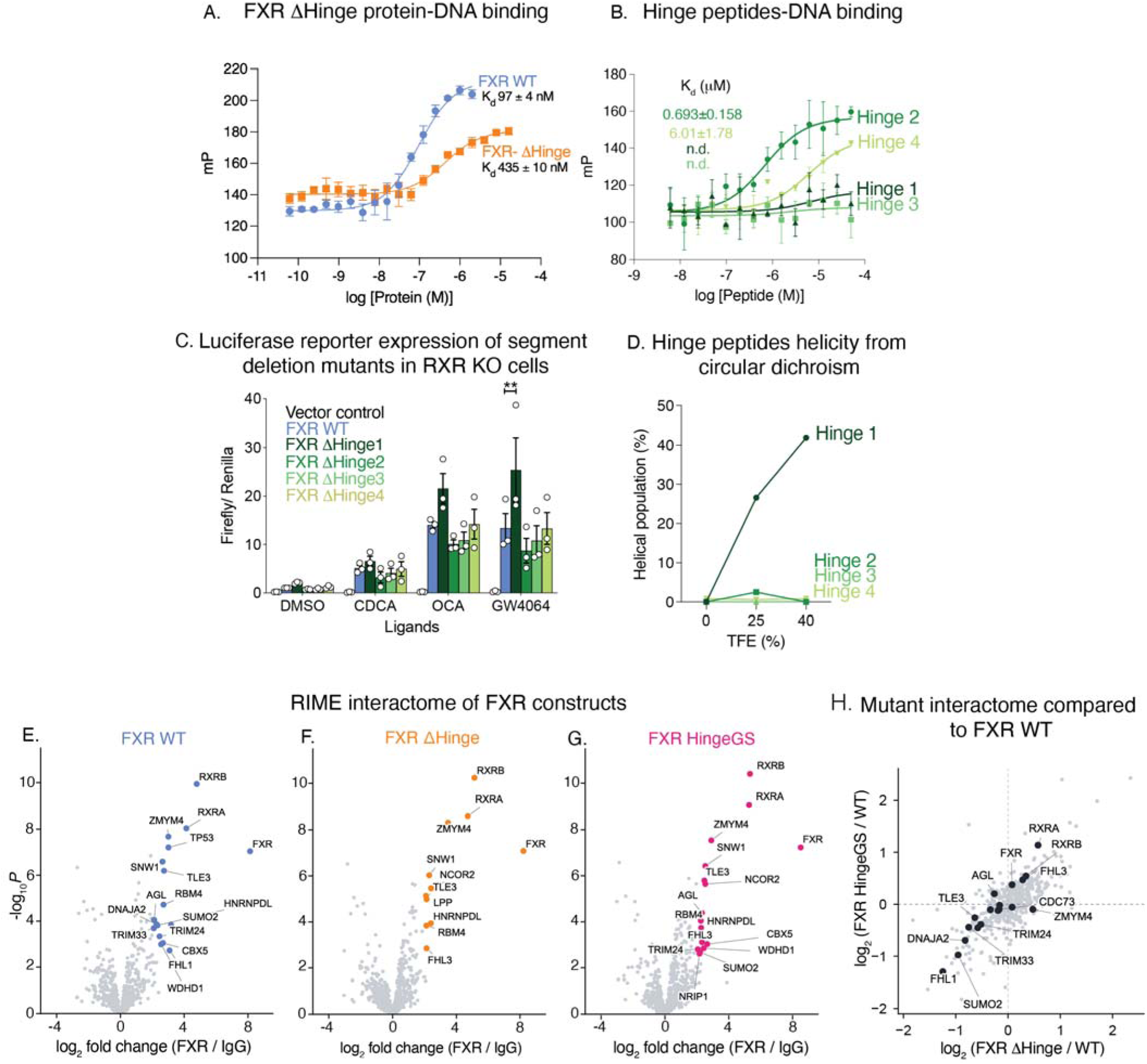
The hinge enhances DNA binding, adopts helical structures, and modifies the FXR interactome. **(A)** Fluorescence polarization assay to determine DNA-binding affinity of purified full-length FXR WT and ΔHinge proteins. DNA is 20 nM FAM-labeled IR-1 response element. Data represents average of three independent replicates with SEM error bars. **(B)** Fluorescence polarization assay to determine DNA-binding affinity of synthesized FXR Hinge1, Hinge2, Hinge3, Hinge4 peptides. DNA is 10 nM FAM-labeled IR-1 response element. Data represents average of two independent replicates with SEM error bars. **(C)** Luciferase reporter activity of FXR ΔHinge1, ΔHinge2, ΔHinge3, ΔHinge4 at an IR-1 response element in HeLa RXR-KO cells. Firefly/renilla luciferase signals are reported by normalizing all values to the FXR WT-DMSO condition. Ligand concentrations OCA/GW4064: 10 μM. Data points represent 3 independent biological replicates that are the average of 3-4 technical replicates each. Error bar: SEM. Statistical analysis: 2-way ANOVA followed by a Dunnett’s post-hoc test **** p<0.0001, *** p<0.001, ** p<0.01, * p<0.05, ns p>0.05. If significance is not indicated between WT and mutants, then the difference is not significant. **(D)** Helical population of hinge peptides at different TFE concentrations, measured from circular dichroism spectroscopy. Volcano plots showing log_2_ fold change of LFQ intensity of an interactor pulled down by FXR bait or IgG isotype control antibodies vs p-value for **(E)** FXR WT **(F)** FXR ΔHinge **(G)** FXR HingeGS. **(H)** Interactome of the mutants compared to the FXR WT interactome. Heatmap of the same is shown in **Fig. S21.**

While FXR ΔHinge showed a gain of transcriptional function in WT cells, a loss of activity was observed in RXR? KO cells. Based on our simulations, we hypothesized that this reduction resulted from loss of DNA binding contributions from the hinge. To test this hypothesis, we assessed the effect of deleting the Hinge1-4 segments on FXR transcription in RXR? KO cells **(Fig 5C)**. We note that activity is slightly reduced in both the ΔHinge2 (containing the 210-KRLRK-214 fragment) and ΔHinge3 fragments. While not statistically significant, the observed reduction suggests that DNA binding is likely impaired in the deletions and may not be localized to just one of the segments. Unexpectedly, ΔHinge1 reveals a gain of function, suggesting that the presence of the Hinge1 fragment inhibits RXR?-independent transcriptional activity of FXR.

Simulations also suggest the existence of helical structure in the hinge. We note that Alphafold also predicted a long alpha helix in the N-terminal of the hinge. To experimentally validate these observations, we performed circular dichroism (CD) spectroscopy on the four hinge peptides (**Fig 5D, Fig S20**). All peptides showed a primarily random coil structure in phosphate buffer. Since disordered protein regions often remain unstructured in the absence of interactors, we used trifluoroethanol (TFE) as a biomolecular crowding reagent to stabilize secondary structures. At two TFE concentrations (25%, 40%), no alpha helix was observed in Hinge2, Hinge3 and Hinge4. However, Hinge1 transitioned toward alpha-helical populations on adding increasing amounts of TFE.

Finally, simulations indicated that the domain architecture of FXR is altered by the modifications to the helix, evidenced by differences in DBD-LBD contact. Changes in the architecture of FXR could potentially influence function by altering its interactions with various partner proteins. To understand how the interactome of FXR is affected by deletion or substitution of the hinge, we analyzed the RIME data. The log_2_ fold change of the FXR bait over the negative IgG control helped identify several interactors for FXR WT, ΔHinge and HingeGS (**Fig 5E-G**). The bait showed the strongest enrichment across all constructs as well as interactions with RXR?/b, confirming that the pulldowns were successful. Several other interactors were identified including transcriptional coregulators encoded by the SNW1, NCOR2, TRIM24, TRIM33, NRIP1 genes. To compare differential interactions between the wildtype and mutant receptors, we calculated the log_2_ fold change of the mutants relative to the wildtype (**Fig 5H**). RXR?/b showed a higher enrichment for both ΔHinge and HingeGS mutants as previously observed. In addition, NCOR2 and LPP were detected in all three ΔHinge and HingeGS pulldowns but in none of the WT pull-downs (**Fig. S21**). TRIM24, TRIM33, FHL1, and TLE3 are transcriptional coregulators for different nuclear receptors which all show lower enrichment in both FXR mutants. SUMO2, a post-translational modifier, is also less enriched in both mutants. Thus, the altered quaternary arrangement of the complexes appears to influence the proteins that FXR interacts with.

## DISCUSSION

While the nuclear receptor hinge has slowly gained a reputation for being more than a flexible interdomain linker, the full extent of its roles in transcriptional regulation remains unknown. Our previous work hinted at important roles for the FXR hinge in mediating interdomain contact and allosteric communication in multidomain models. However, our previous work did not investigate the contributions of the hinge to FXR transcription, nor did it identify specific regions of the hinge responsible for its observed functions. Here, we investigate the structural, dynamic and functional contributions of the hinge using two limiting hinge variants: FXR ΔHinge with a fully deleted hinge, and FXR HingeGS with a fully substituted hinge.

An RXR? KO cell line allowed us to distinguish activity of FXR-RXR? heterodimer from RXR?-independent activity of FXR, i.e. FXR monomer or homodimer. Both variants revealed distinct behaviors in WT versus RXR? KO cells, suggesting that the hinge harbors oligomer-specific roles. While increased transcriptional activity was observed in both variants in wildtype cells, a loss of function occurred in RXR? KO cells. This loss-of-function phenotype was reverted to the gain-of-function phenotype by reintroducing RXR? in the RXR? KO cells. We attribute the RXR?-dependent increase in activity to enhanced dimerization observed in both FXR ΔHinge and FXR HingeGS constructs. Because loss and substitution of the hinge enhances dimerization, as observed in the RIME and two-hybrid experiments, we propose that the FXR hinge specifically constrains RXR? dimerization. This notion is also supported by the extensive contacts observed in simulations between the GS-hinge and RXR? (**Fig. 2G),** compared to very few contacts that the WT hinge makes with the heterodimer partner (**Fig. 2E)**.

Hinge segment deletion mutants were useful for deciphering functional regions, while MD simulations and modeling revealed some important properties of the hinge. AlphaFold3 models predicted a helical structure in the FXR hinge, for which there was no prior evidence. Consistent with these models, CD measurements revealed a transition from random coil to alpha-helix in the hinge, confirming that interactors can induce helix formation in the hinge. This suggests that adjacent domains can modulate the structure of the hinge. While CD only predicted helicity in the Hinge1 fragment, we note that MD predicts helical structure that persists into Hinge3. One possibility is that the configuration of domains and DNA arrangement in different oligomeric states could modulate the helical content in the hinge. The Ramachandran plots with the hinge dihedral angles revealed the distinct behavior of Thr223 in the oligomeric states. Despite some residues beyond Thr233 being alpha-helical in the AlphaFold3 model of the WT monomer, they uncoiled during the simulation. On the other hand, those residues past Thr233 were predicted to be disordered in the WT heterodimer, but they adopted helices during the simulation. This transition between ordered and disordered states may be a mechanism that tunes the length of the hinge, allowing it to be tolerated in different architectural contexts.

We also confirm a role for the hinge in DNA binding, another feature that was predicted from our simulations. While our FP data suggest that DNA binding is ∼4.5 times stronger in the presence of the hinge and is primarily driven by the 210-KRLRK-214 fragment from Hinge2, we note that MD predicts that Hinge3 also approaches DNA closely in FXR monomer. Previous studies by Jiang et al. reported a 95 nM Kd for binding of FXR DBD to IR-1 DNA(*16*), which is close to our calculated Kd (97.4 nM). Importantly, they purified the DBD along with a portion of the hinge, including the 210-KRLRK-214 fragment. Thus, our findings indicate that the hinge contributes considerably in the previously reported DNA-binding study.

A surprising result was that deletion of Hinge1 increased FXR transcriptional activity in the RXR? KO cell line, indicating that this region is inhibitory in monomeric FXR. Our data provide two potential explanations. First, a conformational effect, where Hinge1 supports a heterodimer-competent FXR conformation, which upon its removal, favors the RXR?-independent transcriptional state. We also note that the disordered-to-ordered transition occurs in Hinge1, which could play a role in modulating the hinge for distinct oligomeric forms. This region lies in the carboxy-terminal extension (CTE) of the DBD which has often been reported to have helices and also influence heterodimerization. In thyroid receptor (TR), Asp69 in the CTE enhanced RXR heterodimerization by forming a salt bridge with Arg38 in the RXR DBD and there was 24-residue long alpha helix closely following Asp69 (*17*). The full-length crystal structure of PPARγ-RXR? showed that the RXR? CTE formed a dimer interface with the PPARγ LBD (*18*). High-resolution structural or dynamic characterization (e.g HDX-MS) of FXR monomer vs heterodimer would be needed to confirm how Hinge1 adapts structurally during oligomerization. The second possible explanation for the increased Hinge1 activity is that Hinge1 mediates specific unfavorable interactions, e.g. with corepressors, which reduce activity. While our RIME data confirm that loss of the hinge alters the FXR interactome, more detailed investigations would be needed to understand how distinct hinge segments affect these interactions.

RIME proteomics also identified several transcriptional regulators in the FXR interactome. It will be necessary to assess the roles of the coregulators such as TRIM24, TRIM33 and FHL1 that are less enriched in ΔHinge and HingeGS. These coregulators can be coactivating or corepressing depending on the context of the specific nuclear receptor and the unique transcriptional machinery recruited by them. For example, TRIM24 acts as a coactivator in estrogen receptor (ER), while it suppresses transcription by retinoic acid receptor (RAR) (*19*, *20*). FHL1 has been shown to interact with ER and suppress downstream transcription and TRIM33 has recently been found to be necessary for optimal androgen receptor activity (*21*, *22*). Interestingly, in our experiment, RXR? and SUMO2 lie on either extremes by being greatly enriched and less enriched respectively, compared to the WT. For FXR specifically, SUMO2 conjugation at K277 in the LBD has previously been reported to block interaction with RXR? (*23*). When we deleted or substituted the hinge, SUMO2 interactions were diminished, which might have favored increased interactions with RXR? consistent with the RIME data. This reduced SUMO2 interaction can be hypothesized to arise from the altered quaternary structure of the hinge mutants.

In summary, we demonstrate that the FXR hinge is a modulator of oligomeric states of the receptor. The hinge influences the quaternary structure and function of the entire protein using a combination of its own conformational features, DNA-binding capabilities and the ability to influence FXR interaction with its obligate heterodimer partner.

## MATERIALS AND METHODS

### 1. Plasmids and Cloning

All constructs were cloned using a Gibson assembly workflow unless specified. The template plasmid was linearized using PCR, the amplicon for which served as the vector for the assembly. The insert was either PCR-amplified from another plasmid or obtained as a single stranded oligo from Integrated DNA Technologies, USA. The fragments were assembled using the GenBuilder Plus Cloning Kit from GenScript, USA. The cloned constructs were validated using both Sanger sequencing and whole plasmid sequencing at the Genomics Core Facility at Penn State. Refer to **Table S1** for further details.

### 2. Cell culture and Luciferase Reporter Assay

HeLa and HepG2 cell lines were obtained from the Sartorius Cell Culture Facility at Penn State. HeLa-RXR? knockout cell line was obtained from AcceGen, NJ, USA. All cell lines were cultured in DMEM containing 10% FBS, supplemented with 2mM L-glutamine, in T75 flasks until ready to be seeded in 96-well plates. HeLa wildtype and HeLa-RXR? KO cells were seeded at 10^4^/well while HepG2 was seeded at 3×10^4^/well for all experiments. After 24 hours, the cells were transfected with the following expression/reporter plasmids i) FXR WT or mutants (pcDNA3.1+) ii) RXR? (pcDNA3.1+; only in HeLa wildtype and HepG2) iii) Firefly luciferase reporter driven by minimal promoter containing IR-1 response element (pgl4.27) iv) internal control Renilla luciferase driven by CMV promoter (pRL-CMV). Plasmid amounts used per well: all FXR constructs – 5 ng, RXR? 5 ng (if used), 50 ng IR-1, 1 ng Renilla. For every negative receptor control, equal amount of pcDNA3.1 vector DNA was used. Plasmid mixture were prepared in OptiMEM and FuGENE HD was added in a ratio of 1:2.5 (DNA:FuGENE). 24 hours post-transfection, the cells were treated with ligands or the vehicular control DMSO. After another 24 hours, the firefly and renilla luciferase luminescence readouts were measured using Promega’s Dual Glo Luciferase Assay system kit and in Spectramax iD5 plate reader. The firefly luciferase RLU was normalized by the renilla luciferase RLU before further analyses. All data were analyzed using GraphPad Prism 11.

For luciferase assays with SRC2 coactivator, 10 ng of SRC2-pcDNA3.1+ was added and 10 ng empty pcDNA3.1+ was used as the control. The other plasmid amounts were kept same as above.

For mammalian two-hybrid assays, Gal4 DBD constructs were cloned in pBIND vector and VP16 constructs were in the pACT vector. The renilla luciferase internal control gene is also expressed by the pBIND vector. The Gal4 UAS-driven firefly luciferase reporter was present in the pg5luc vector. For transfection, 10 ng of each plasmid was used. The positive controls used were pACT-MyoD and pBIND-ID. The protocol followed for this assay is same as described above.

### 3. Immunofluorescence microscopy

Cells were seeded at 150,000/well (in 12-well plates) on 1.5 mm thick glass coverslips. At about 60% confluency, cells were treated with 500 ng of pcDNA3.1 FXR plasmids. 24 hours post-transfection, cells were treated with 10 μM OCA and left for 6 additional hours. The cells were then fixed with 4% paraformaldehyde for 20 minutes and permeabilized with 0.5% TritonX in PBS for 10 minutes. They were washed three times with 0.05% Tween20 in PBS for 2 minutes each. FXR antibody (SantaCruz sc-25309) was diluted 1:50 in PBS+5% BSA and the cover slips were incubated with the antibody for 1 hour at room temperature. They were washed again three times with 0.05% Tween20 in PBS for 2 minutes each. Secondary anti-mouse antibody with AlexaFluor488 (Thermo Fisher Scientific Cat# A-11001) was diluted 1:2000 in PBS+5% BSA and added to the cover slips for 1 hour at room temperature. They were washed again three times with 0.05% Tween20 in PBS for 2 minutes each. The nuclei were stained with 1:10000 diluted DAPI for 10 minutes. For the final time, they were washed three times with 0.05% Tween20 in PBS for 2 minutes each. The cover slips were mounted on glass slides with Prolong Gold Antifade mounting media.

The slides were then imaged in a Zeiss LSM 880 confocal microscope at the Microscopy Core Facility at Penn State. Cells were imaged with a 20X or a 63x-oil objective. Acquisition parameters were kept constant across all constructs. Images were analyzed in ImageJ and post-acquisition processing, if any, was applied uniformly across all images. All imaging was repeated twice times with similar outcomes (see Supplementary Material for representative images from each replicate).

### 4. Western Blot

Cells were seeded in 6-well plates at a density of 300,000 cells/well (wildtype HeLa) or 600,000/well (HeLa RXR-KO). At 60-70% confluency, they were transfected with 1 μg plasmid DNA per well (2 wells per construct). 30 hours after transfection, the cells were harvested in a total of 500 uL RIPA buffer containing protease inhibitor cocktail (per construct). After scraping the cells off the surface, the plate was left to shake at 4°C for 30 mins and was later spun down at highest speed for 20 minutes and the pellet was discarded. The protein concentration of the cell lysates were measured using a Bradford assay. 30 μg cell lysates were denatured with DTT-containing loading dye at 95 °C for 15 mins and loaded on a tris-glycine 4%-12% acrylamide gel. Precision Plus Protein Dual Color ladder from Bio-Rad was used. The gel was run in standard tris-glycine running buffer at 80V for 3 hours in the cold room. PVDF membrane was prepared by charging with methanol for 1 minute and equilibrating in standard transfer buffer for 20 minutes before assembling the membrane-gel sandwich in a transfer cassette. A wet transfer was performed at 4 °C, for 2 hours at a constant 400 mA current. The membrane was then blocked for 10 minutes using EveryBlot blocking buffer from Bio-Rad. The membrane was incubated with the primary antibody against FXR overnight at 4 °C and then washed three times with TBST for 10 minutes each. The secondary antibody was added and incubated at room temperature for 1 hour and washed again with TBST three times for 10 minutes each. The Pierce ECL Western Blotting substrate was used to detect the chemiluminescence before imaging with a Bio-Rad ChemiDoc imaging system. The membrane was stripped for using a mild stripping buffer 15 minutes and washed with TBST three times for 10 minutes each. The membrane was blocked for 10 minutes before incubation with the GAPDH antibody for 1 hour at room temperature. The blot was washed three times with TBST before adding the secondary antibody for 1 hour at room temperature. The ECL substrate was added and the blot was again imaged.

Antibodies used are as follows: for detecting FXR constructs, primary antibody: rabbit polyclonal FXR cat# 25055-AP-1 from Proteintech (diluted 1:1000 in blocking buffer), secondary antibody: anti-rabbit IgG HRP cat# ab97051 from Abcam (1:10000 in blocking buffer). For detecting GAPDH, primary: mouse monoclonal GAPDH cat# SantaCruz sc47724 (1:100 in blocking buffer), secondary antibody: anti-mouse IgG HRP cat#sc-525409 from SantaCruz (1:1000 in blocking buffer).

### 5. Structural modeling of FXR heterodimer complexes

We used AlphaFold3 (*24*) to generate structures of the complexes. The sequences used were from: FXR Uniprot Q96RI1-1; a Uniprot P19793-1. The ΔHinge and HingeGS sequences used were as described earlier in the Plasmids and Cloning methods. Four zinc atoms were added to the input. The DNA sequence used was 5’-AACTGAAGGTCAGTGACCTAAGTGA-3’ and its reverse complement. All models were predicted with seed 1, which generated five relaxed structures. The models with rank 0 was chosen for the study. Once generated, the FXR NTD (1–119) and RXR? NTD (1–132) were deleted from the structures. The FXR-RXR? LBD dimer from PDB 6A60 (*25*) was then aligned with the AlphaFold3 structures to place the RXR ligand 9cRA in the ligand binding pocket. Similarly, PDB 1OSV (*26*) was aligned to place OCA in the FXR ligand binding pocket. The models with the ligands inserted and the NTDs deleted were used for downstream molecular dynamics studies. The same procedure was followed to model the monomeric FXR-DNA complexes.

### 6. Accelerated molecular dynamics simulations

The starting models generated from AlphaFold3. The complexes were prepared as described previously (*27*). The ligands were parameterized in Antechamber (*28*, *29*). LEaP from AmberTools22 was used to prepare the complexes for simulations(*30*). The FF19SB forcefield was used for the proteins (*31*), Generalized Amber Force Field (GAFF2) for the ligands, and OL15 for DNA (*32*). The complexes were solvated with a TIP3P truncated octahedron water box with a 10 Å clearance distance on all sides. Since all complexes had a net negative charge, Na^+^ ions were added to charge-neutralize the complex. Some water molecules were replaced with Na^+^ and Cl^−^ ions to simulate a 150 mM NaCl environment. Once all parameter files and initial coordinates were generated, the structures were minimized, heated and equilibrated using Amber22. Minimization was done in four stages: i. 500 kcal mol^−1^ Å^−2^ restraint on all solute atoms (protein, DNA, ligands, zinc) ii. 100 kcal mol^−1^ Å^−2^ restraint on all solute atoms iii. 100 kcal mol^−1^ Å^−2^ restraint on DNA, ligands and zinc iv. No restraint on any atoms. Each energy minimization was done with 5000 steps of steepest descent followed by 5000 steps of conjugated gradient minimization. After minimization, the system was heated to 300 K using a 100 picosecond NVT simulation with a 10 kcal mol^−1^ Å^−2^ restraint on all solute atoms. The heated system was equilibrated for 5 ns with a 10 kcal mol^−1^ Å^−2^ restraint on all solute atoms in the NPT ensemble at 300K and 1 atm. Temperature was controlled by a Langevin thermostat with a collision frequency of 1 ps^−1^, and pressure with the Berendsen barostat using isotropic scaling and a 2 ps-relaxation time. Following this, a 5 ns production MD was run with no positional restraints. For all dynamics, a 2 femtosecond timestep was used with the SHAKE algorithm constraining bonds involving hydrogens. Long-range electrostatics were treated with the particle mesh Ewald method, with a 10 Å cutoff for direct-space electrostatics and van der Waals interactions. The 5ns production run was used to calculate parameters for applying the dual boost potential for the accelerated MD production runs. All input files were prepared as instructed in the Amber manual. The aMD production runs were run in two independent replicates for 500 ns each in GeForce RTX 4090 NVIDIA GPUs and concatenated in the end for downstream analyses.

### 7. Trajectory processing and aMD analysis

The combined aMD trajectories were stripped of solvents for downstream analyses. All metrics were calculated with CPPTRAJ (*33*).

Contact maps: For every residue pair, the distance between every possible atom pair combination (one from each residue) was calculated. The fraction of simulation time a particular atom pair was under 4.5 Å was calculated and such fractions were summed across all atom pairs for that residue pair. These summed contact frequencies were plotted in the figures.

RMSD: To calculate the RMSD of the LBD, the DBD was RMS-fitted across all frames but the LBD was not fitted. The RMSD of the LBD was calculated using the reference LBD structure from the first simulation frame.

Dihedral angle/ Radius of gyration: All phi and psi dihedral angles and radii of gyration were calculated using CPPTRAJ’s packages.

Hinge-DNA distance: For a particular hinge residue, the distance from its alpha carbon was calculated to every DNA-nucleotide’s C5 atom in the sugar ring. The minimum distance was noted for each frame and the average and standard deviation was calculated over the entire simulation. This was repeated for every hinge residue and plotted.

### 8. Protein expression and purification

FXR WT (residues 120-476; DBD-Hinge-LBD) and FXR ΔHinge (residues 120-196, 225-476; DBD-Hinge) were cloned in pMAL vectors to be expressed as MBP-His_10_-FXR fusion. BL21 DE3 cells were transformed with the plasmid and a fresh colony was used to inoculate an overnight 50 mL LB starter culture. Two flasks with 1 L LB media containing 10 mg/mL ampicillin was inoculated with 10 mL of the starter culture each and shaken at 37 °C, 200 rpm until the OD_600_ reached ∼0.6. The flasks were then transferred to a shaker at 18 °C and kept for 1.5 hours before inducing protein expression with IPTG to a final concentration of 0.4 mM. Chenodeoxycholic acid (CDCA) was dissolved in ethanol and added to a final concentration of 50 μM. The flask was shaken at 18 °C, 200 rpm for 18 hours. The culture was spun down at 7000 RPM for 10 minutes at 4 °C. The pellet was resuspended in 25 mL of lysis buffer and sonicated for 30 minutes in a 30sec OFF-10 sec ON cycle. The lysates were spun at 14000 rpm for 40 min at 4 °C. For the Ni-affinity chromatography, the lysates were loaded onto Nuvia IMAC columns from Bio-Rad that was already equilibrated with Buffer A. The column was washed with Buffer A before eluting the fusion protein with 50 % Buffer B. The eluted protein was treated with TEV protease (1 mg protease for 100 mg substrate) and transferred to a dialysis membrane and left overnight at 4 °C in dialysis buffer. A reverse Ni-affinity chromatography was run to make the MBP-His tag bind to the column and the cleaved FXR protein was collected with Buffer A. The bound MBP-His was eluted with 50% Buffer B. The eluted FXR protein fraction was concentrated to about 3.5 mg/mL (7 mL) for the final size exclusion chromatography step. Samples were loaded onto a Bio-Rad SEC650 column using a 500 mL loop and eluted with SEC buffer. Fractions were collected at the appropriate elution volume that was predetermined using known molecular standards. They were concentrated down to about 0.5 mg/mL for FXR WT and 2.2 mg/mL for FXR ΔHinge.

Buffer A: 50 mM Tris pH 8, 500 mM NaCl, 25 mM imidazole, 10% glycerol, 0.05% TritonX-100, 1 mM DTT, 20 μM CDCA; Buffer B: Same as Buffer A but 500 mM imidazole instead; Lysis Buffer: Buffer A + 10 mg/mL DNaseI + protease inhibitor cocktail tablet (Roche); Dialysis buffer: 30 mM HEPES pH 7.4, 300 mM NaCl, 1M DTT, 5% glycerol, 20 μM CDCA, 0.05% TritonX-100; SEC buffer: 50 mM HEPES pH 7.4, 150 mM NaCl, 1 mM DTT, 5% glycerol, 20 μM CDCA

SDS-PAGE gel and size exclusion chromatograms of the proteins are shown in **Fig. S17.**

### 9. Fluorescence polarization assay

DNA binding was measured by using a FAM-labeled DNA. A labeled 5’-FAM-ACCAAGGTCAATGACCTCGG-3’ and its unlabeled reverse complementary strand were ordered from IDT. The individual strands were diluted to 4 μM in water and equal volumes were mixed to anneal together at 95 °C for 10 mins before gradually cooling to 4 °C. This 2 μM double-stranded DNA stock solution was diluted to 60 nM in binding buffer (50 mM HEPES (pH 7.4), 150 mM NaCl, 5% glycerol, 1 mM DTT). In a 384 well plate, 20 μL of binding buffer was added to one column. 20 μL of 3x concentrated protein was added to the first row and serially diluted down the column by transferring 20 μL each time. Finally, 10 μL of 60 nM DNA was added to each to get a final labeled-DNA concentration of 20 nM. Three technical replicates were done for each protein concentration. The plate was centrifuged at 1000 rpm for 1 minute and incubated for 1 hour. The fluorescence polarization was measured at Ex/Em 385/425 nm using the SpectraMax iD5 plate reader and g-factor of 0.3. The polarization values were fit using the equation Y=Bottom + X*(Top-Bottom)/(EC_50_ + X), where top and bottom correspond to the plateau values on the y-axis. This equation corresponds to the “[Agonist] vs response (three parameters)” non-linear fit in GraphPad Prism11. The EC_50_ is reported from the fit of three independent experiments and error reported is the SEM of the EC_50_s calculated from the individual experiments. For binding assay of the peptides, the final DNA concentration was 10 nM and the buffer used was 10 mM potassium phosphate buffer.

### 10. Peptide synthesis and purification

Synthesis of peptides Hinge 1-4 was performed through Fmoc-based solid phase peptide synthesis on a Liberty Blue 1.0 Automated Microwave Peptide Synthesizer (CEM, Matthews, NC), as previously described (*34*). In brief, peptide sequences were assembled on 0.6 mmol/g Rink Amide ProTide resin by coupling Fmoc-protected amino acids (1 M in dimethylformamide (DMF)) using 0.5 M diisopropylcarbodiimide and 1 M Oxyma. After each coupling, Fmoc deprotection was performed using 20% piperidine in DMF. Following synthesis, peptide-loaded resin was washed with DMF and methylene chloride, dried under vacuum, and lyophilized overnight. Resin cleavage and side chain deprotection was performed by stirring resin in 10 μL of cleavage cocktail (90:5:3:2 trifluoroacetic acid (TFA), thioanisole, 1,2-ethanedithiol, and anisole) for 3 h under argon at room temperature. Cleaved peptides were isolated by filtration through a fritted funnel, followed by precipitation in ice-cold diethyl ether, and centrifugation at 3000g for 10 min. Supernatant fraction was discarded and pelleted precipitate was dried, first under Argon gas and then on the lyophilizer overnight.

Peptide purification was performed using a reverse-phase HPLC (Shimadzu, Columbia, MD) system on a Phenomenex Semi-Prep Luna® Omega PS C18 column (Torrance, CA). Crude peptides were dissolved in solvent A (0.1% TFA in water) at 0.5 mg/mL and loaded on the column in 5 mL increments. Chromatographic separation and fraction collection of purified peptides was conducted at 40 °C and a flow rate of 5 mL/min, using a linear gradient (1% increase per min) towards Solvent B (90% LC-MS grade acetonitrile in water with 0.1% TFA). Finally, multiple pure fractions were combined and frozen in a −80 °C freezer, followed by an overnight lyophilization. Peptide purity was evaluated using LC-MS ESI data acquired through chromatographic separation of purified fractions on a Phenomenex Luna® Omega C18 column (Torrance, CA) followed by positive ion detection on a Shimadzu LCMS-2020 single quadrupole mass spectrometer. Peptide solutions (0.5 mg/ml) were dissolved in Solvent A (LC-MS grade water with 0.1 % formic acid), passed through a 0.2 µm centrifugal filter, and loaded on the column. Analyte separation was achieved by application of a linear gradient (1% increase per minute) towards Solvent B (90% LC-MS grade acetonitrile in water with 0.1% formic acid) using 0.5 mL/min flow rate at 40 °C. All peptides were equal to or greater than 90% in purity. MS data were processed using Shimadzu LabSolutions software (version 5.135). HPLC chromatograms and LC-MS data are provided in **Fig. S18, S19**, and **Table S2.**

### 11. Circular Dichroism Spectroscopy

Circular dichroism measurements were measured using a Jasco J1-500 spectropolarimeter. The far-UV CD spectra of the peptides were obtained in the 185-320 nm sprange The peptide concentration used was 100 μM and the buffer was 10 mM potassium phosphate. Samples were kept in a 1 mm path length quartz cuvette. The spectra were recorded three times each for the buffer and the peptides and averaged. The peptide spectra was corrected by subtracting the buffer spectra (phosphate buffer or phosphate buffer with TFE). The raw values were converted to molar ellipticity using the formula [θ]_λ_= θ/(10.L.C), where θ is the observed ellipticity in milli degrees, L is the cuvette’s path length in cm, and C is the peptide’s molarity.

### 12. Rapid immunoprecipitation mass spectrometry of endogenous proteins (RIME)

HeLa cells were grown in 150 mm dishes and, at ∼60% confluency, transfected with 10 µg of plasmid per dish. After 24 hours, cells were treated with the FXR agonist obeticholic acid (OCA; 10 µM) for 6 hours, then crosslinked and processed for RIME as previously described (*35*, *36*). For each construct (FXR-WT, FXR-ΔHinge and FXR HingeGS) three immunoprecipitations of 1.6×10^7^ million cells each were performed with 5 μg of anti-FXR antibody (Santa Cruz Biotechnology, sc-25309 X) coupled to 100 μl of Protein G beads (Invitrogen, 10004D) alongside and IgG isotype control from the same chromatin preparation. Bound proteins were digested on the beads with trypsin, without reduction or alkylation, first overnight at 37 °C in 10 µl of trypsin (20 ng/µl; Promega, V5111) and then for a further 4 hours after adding 1 µl of trypsin at 200 ng/µl. Peptides were cleaned up with the Phoenix 96x kit (PreOmics, P.O.00023) according to the manufacturer’s protocol, resuspended in 8 µl of 0.1% formic acid in water with brief bath sonication, and quantified with the Pierce Quantitative Fluorometric Peptide Assay (Thermo Fisher Scientific, 23290).

### 13. Mass spectrometry for RIME samples

Mass spectrometry data acquisition was performed on a timsTOF HT mass spectrometer with a CaptiveSpray 2 ion source (Bruker Daltonics), coupled inline to a nanoflow UltiMate 3000 liquid chromatography system (Thermo Fisher Scientific). The timsTOF m/z and trapped ion mobility dimensions were linearly calibrated before each batch with three ions from the Agilent ESI LC-MS tuning mix. For each sample, 250 ng of peptide was injected, loaded onto an Acclaim PepMap 100 C18 trap cartridge (5 mm × 0.3 mm, 5 µm; Thermo Fisher Scientific, 160454) and separated on a PepSep C18 column (25 cm × 150 µm, 1.5 µm; Bruker Daltonics) at 40 °C and 0.5 µl/min. Solvent A was 0.1% formic acid in water and solvent B was acetonitrile with 0.1% formic acid, and peptides were eluted with a 35-min gradient of 4–35% B (50 min total run time). A sawtooth wash gradient was run after every sample to minimize carryover. Data were acquired in diaPASEF mode (*37*) over m/z 100–1,700 and an ion mobility range of 1/K0 0.65–1.50 V·s cm⁻², with 75 ms accumulation and ramp times, a capillary voltage of 1,700 V and dry gas at 3.0 l/min and 180 °C. The variable window scheme (12 diaPASEF ramps, 36 windows, 1.05 s cycle time) was optimized for RIME samples with py_diAID (*38*). Instrument performance was assessed regularly with injections of 200 ng of K562 peptide digest (Promega), acquired with the same MS methods on the 50-min gradient, and the identifications were compared against the facility’s historical record for the same input, hardware and methods. Identification rates were also monitored in real time during batch acquisition with ProteoScape (Bruker Daltonics).

### 14. Protein identification and quantification for RIME data

Raw data were searched with DIA-NN (version 2.2.0)(*39*) in library-free mode against the human UniProt proteome (Swiss-Prot entries including isoforms; downloaded 19 August 2026). Trypsin specificity was set with up to one missed cleavage. Methionine oxidation, asparagine and glutamine deamidation and protein N-terminal acetylation were set as variable modifications, with a maximum of two per peptide. Match-between-runs was enabled, results were filtered at a 1% false discovery rate at the precursor and protein level, and proteins were quantified with MaxLFQ (*40*). Log2 MaxLFQ intensities were compared with moderated t-tests (limma) (*41*) and P values were adjusted by the Benjamini–Hochberg method. The three immunoprecipitations of each construct were made from a single chromatin preparation. Criteria for interactors and the handling of missing values are described in RIME spreadsheet. Refer to **Fig. S22** for quality control data.

## Acknowledgements

We would like to thank Nidhi Parikh from Dr. Marina Feric’s group at The Pennsylvania State University for her immunofluorescence imaging protocol. We also thank the following cores at The Pennsylvania State University’s Huck Institutes: a) Genomics Core Facility (RRID: SCR_023645) for all Sanger sequencing and Oxford Nanopore whole plasmid sequencing done in this study b) Microscopy Core Facility (RRID: SCR_024457) for confocal imaging done with Zeiss LSM880 confocal microscope c) Biomolecular Interactions Core Facility (RRID: SCR_024458) for circular dichroism spectroscopy using the Jasco J-1500 spectrometer with assistance from Ms. Julia Fecko.

