## Supplementary material for "Intrinsic disorder in a nuclear receptor hinge permits control of oligomeric plasticity": Supplemntal materials


Arumay Biswas *et al.*

*Corresponding author. Email: cdo5093@psu.edu

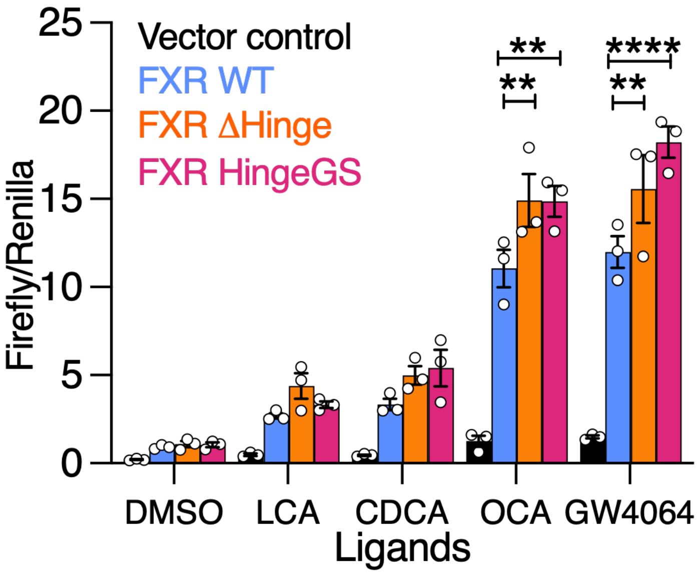



**Fig. S1. Luciferase reporter activity of hinge mutants in HepG2.** Activity of FXR WT, FXR ΔHinge, FXR HingeGS in HepG2 cells. Ligand concentrations: 100 μM for LCA/CDCA and 10 μM for OCA/GW4064. Values are normalized to FXR WT-DMSO condition. Data represents average of 3-4 technical replicates from 3 independent biological replicates. Error bar represents SEM. Statistical analysis: 2-way ANOVA followed by Dunnett’s multiple comparison test. Statistical significance **** $p<0.0001$, *** $p<0.001$, ** $p<0.01$, * $p<0.05$, ns $p>0.05$. If significance is not indicated between WT and mutants, then the difference is not significant.

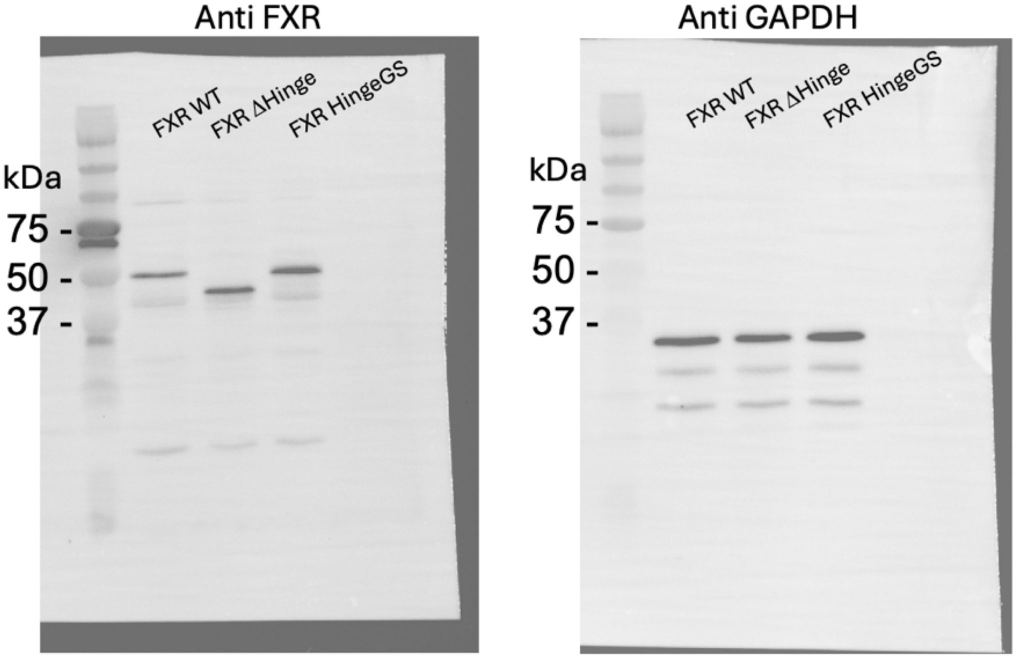


**Fig. S2. FXR hinge mutant expression in HeLa cells.** Uncropped western blot images of FXR WT, FXR ΔHinge and FXR HingeGS in wildtype HeLa cells. Expected molecular weight of FXR WT: 54.8 kDa, FXR ΔHinge: 49.3 kDa, FXR HingeGS 52.3 kDa, GAPDH: 36 kDa

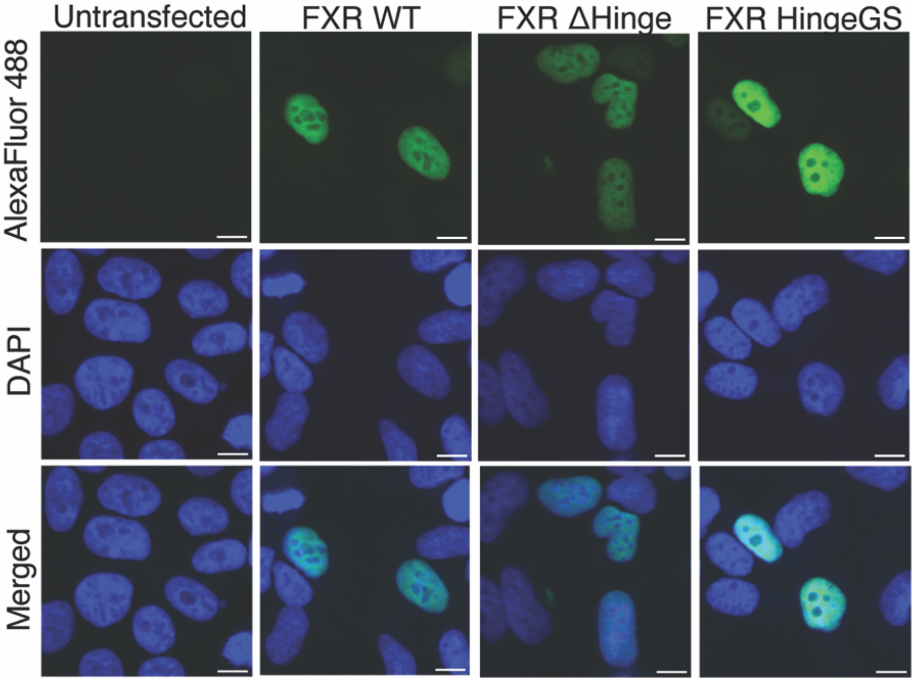


**Fig. S3. Localization of FXR constructs in HeLa cells.** Immunofluorescence showing localization of FXR WT and hinge mutants in HeLa cells. AlexaFluor488 channel is for FXR and DAPI is for nucleus. Images were obtained with a 20x objective in Zeiss LSM880 confocal microscope. Scale bar 10 μm

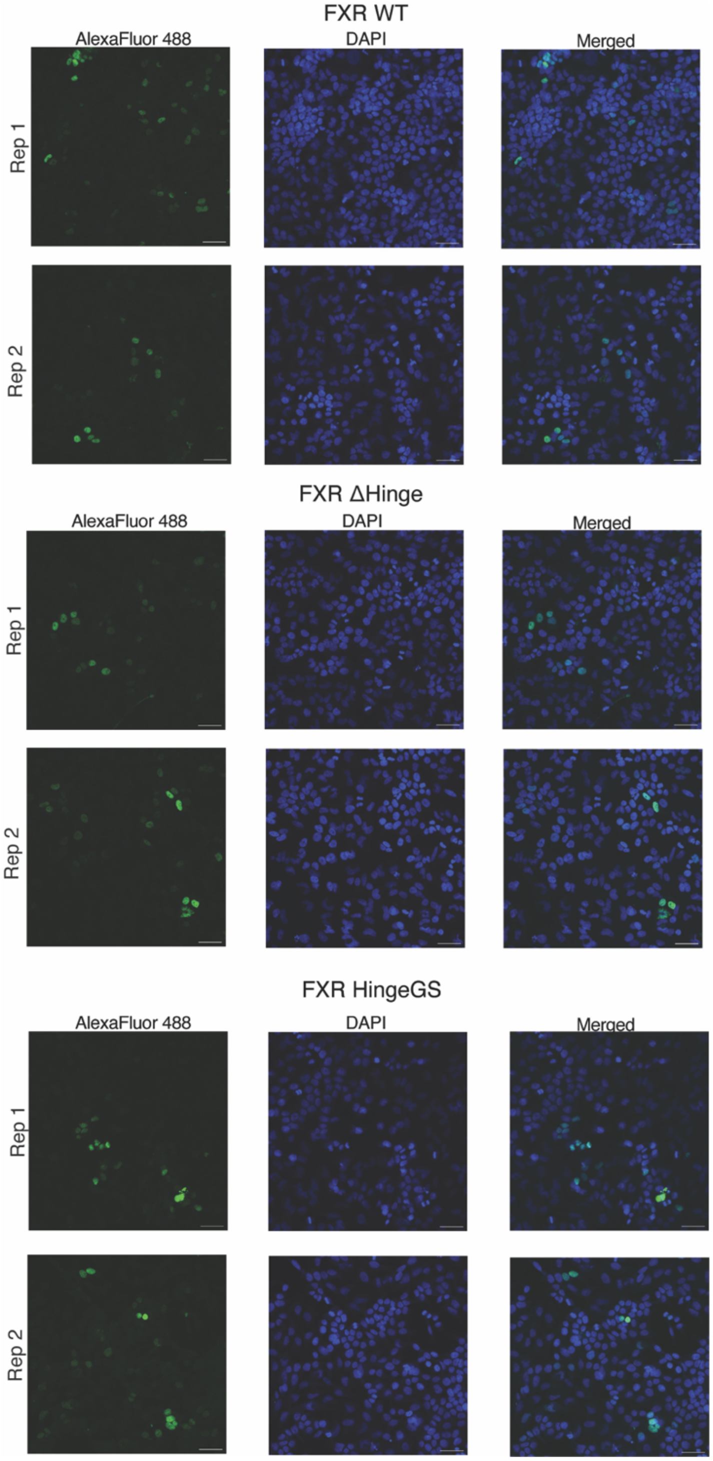


**Fig. S4. Localization of FXR constructs in HeLa cells (replicates).** Representative images from two replicates of the immunofluorescence imaging of the wildtype and mutant FXRs in HeLa cells. AlexaFluor488 channel is for FXR and DAPI is for nucleus. Images were obtained with a 20x objective in Zeiss LSM880 confocal microscope. Scale bar 50 μm

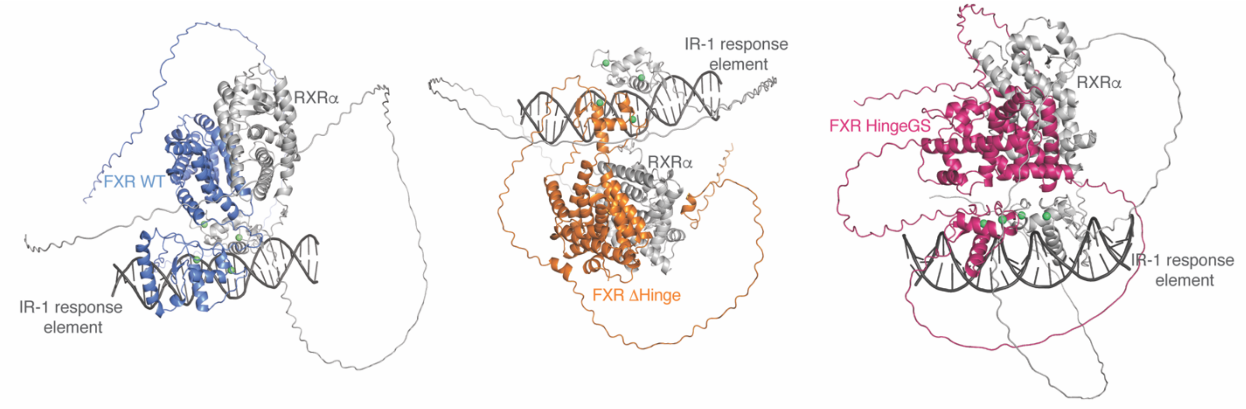


**Fig. S5. AlphaFold3 models of FXR-RXR-DNA.** AlphaFold3 models of FXR WT (blue), FXR ΔHinge (orange), FXR HingeGS (pink) in complex with RXRα (gray) and DNA containing the IR-1 consensus response element.

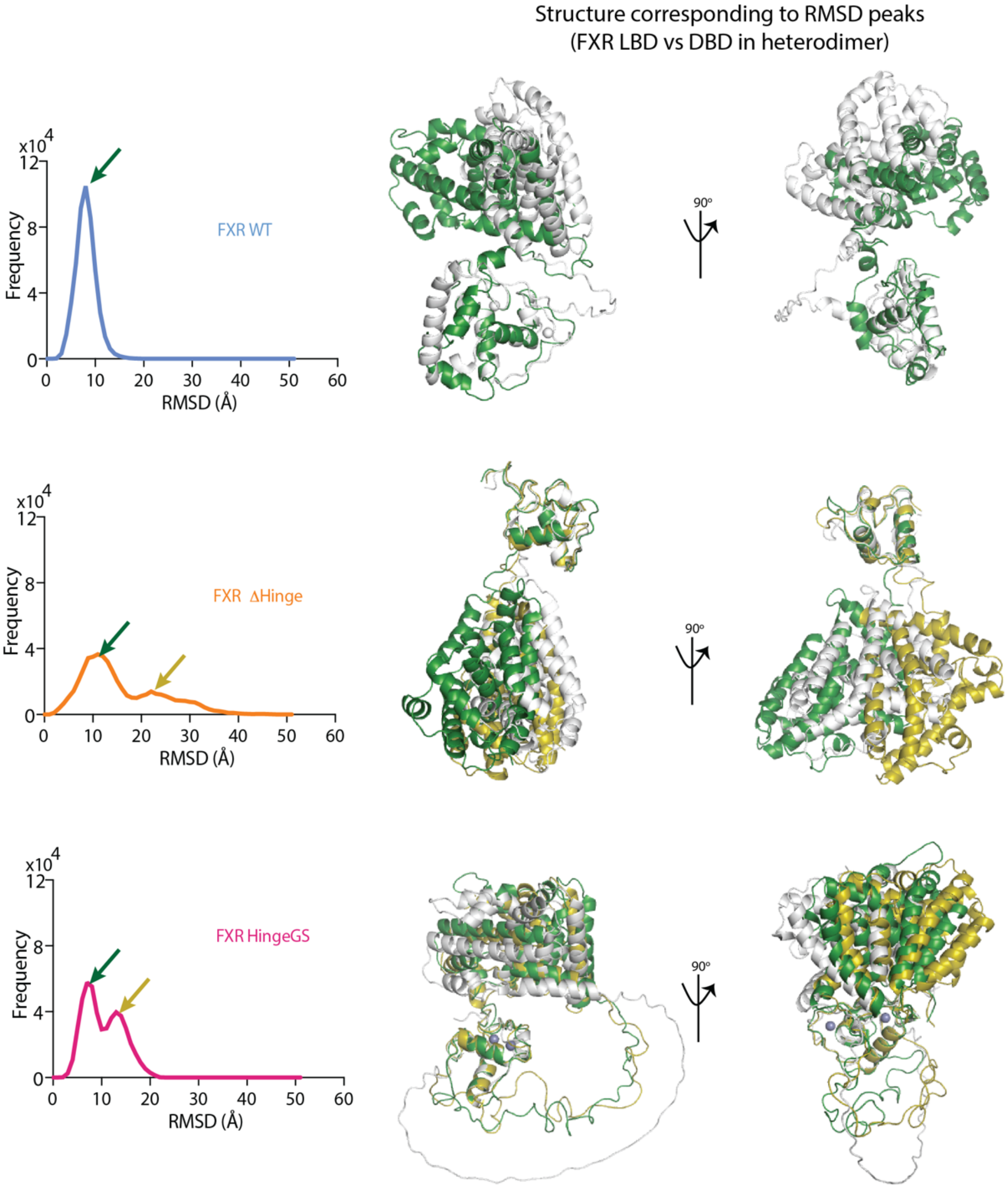


**Fig. S6. Representative structures of FXR in FXR-RXR heterodimer aMD simulations.** Structures corresponding to the RMSD peaks as described in Fig. 2B. FXR is visualized here with the DBD aligned to observe the movement of the LBD. The starting structure of the simulation is colored white and the structures at the peaks are colored green and yellow.

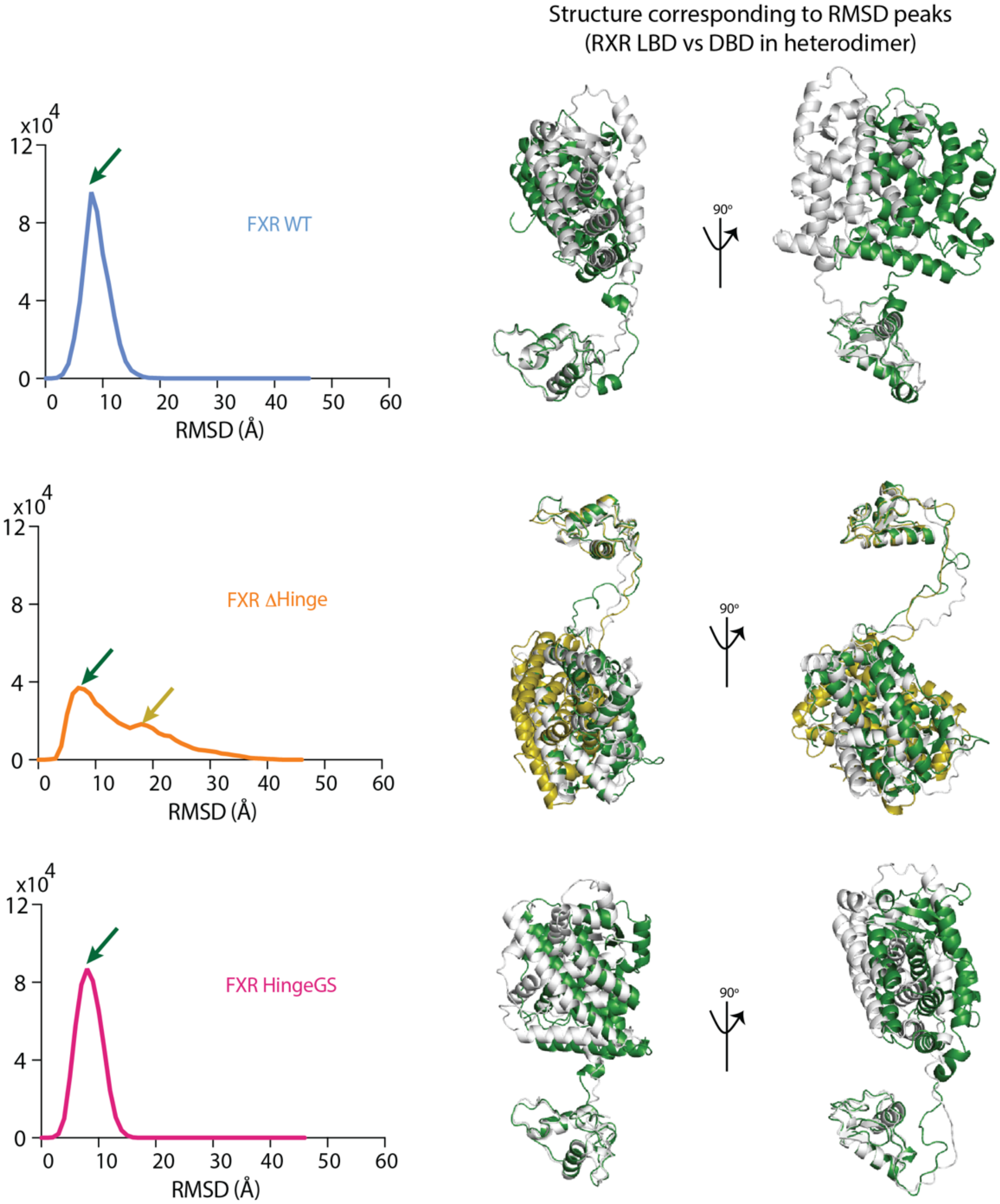


**Fig. S7. Representative structures of RXR in FXR-RXR heterodimer aMD simulations.** Structures corresponding to the RMSD peaks as described in Fig. 2C. RXR is visualized here with the DBD aligned to observe the movement of the LBD. The starting structure of the simulation is colored white and the structures at the peaks are colored green and yellow.

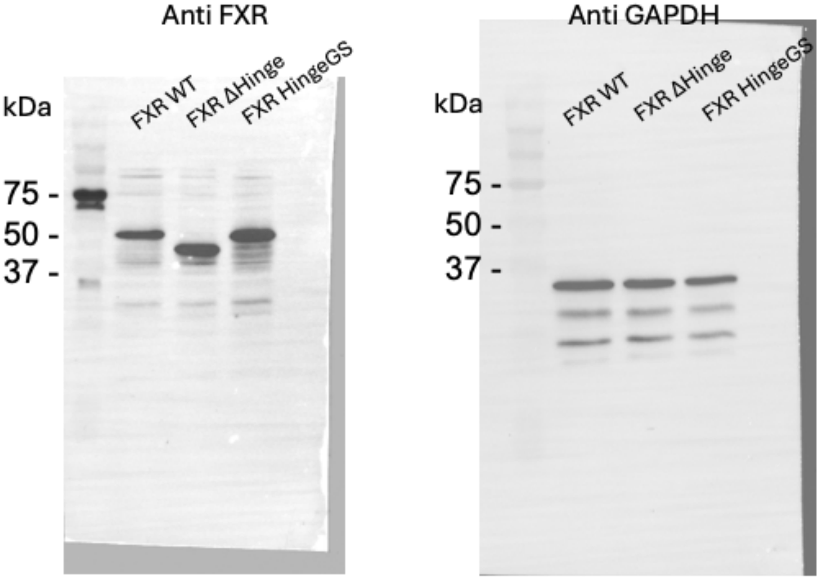


**Fig. S8. FXR hinge mutant expression in HeLa RXRα KO cells.** Uncropped western blot images of FXR WT, FXR ΔHinge and FXR HingeGS in HeLa RXRα KO cells. Expected molecular weight of FXR WT: 54.8 kDa, FXR ΔHinge: 49.3 kDa, FXR HingeGS 52.3 kDa, GAPDH: 36 kDa

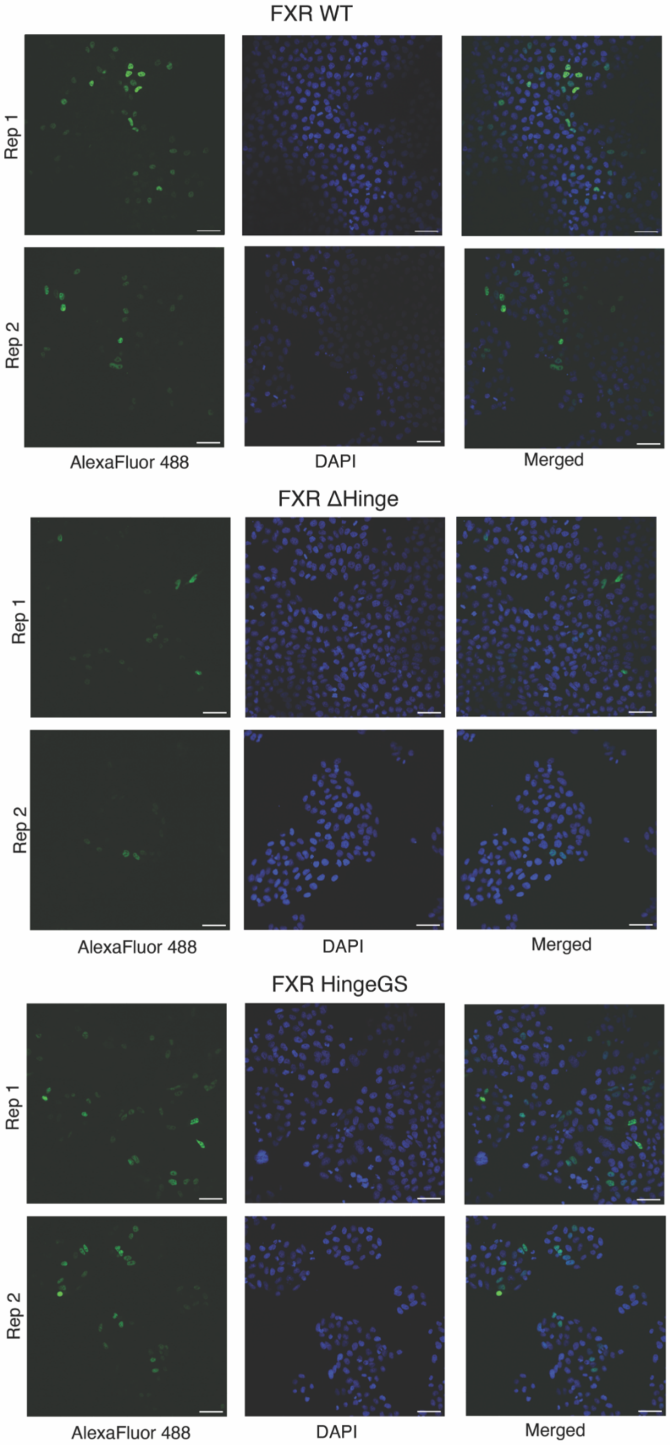


**Fig. S9. Localization of FXR constructs in HeLa RXRα KO cells (replicates).** Representative images from two replicates of the immunofluorescence imaging of the wildtype and mutant FXRs in HeLa RXR KO cells. AlexaFluor488 channel is for FXR and DAPI is for nucleus. Images were obtained with a 20x objective in Zeiss LSM880 confocal microscope. Scale bar 50 μm

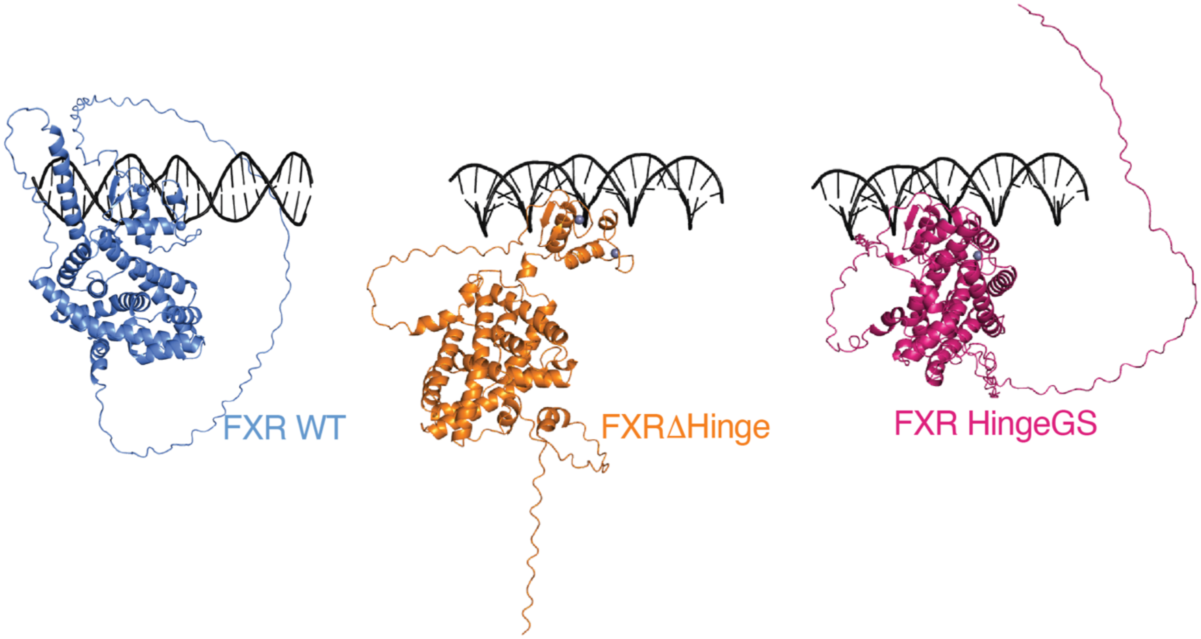


**Fig. S10. AlphaFold3 models of monomeric FXR.** Monomeric models of FXR WT, FXR ΔHinge, FXR HingeGS bound to DNA containing the IR-1 consensus DNA-response element.

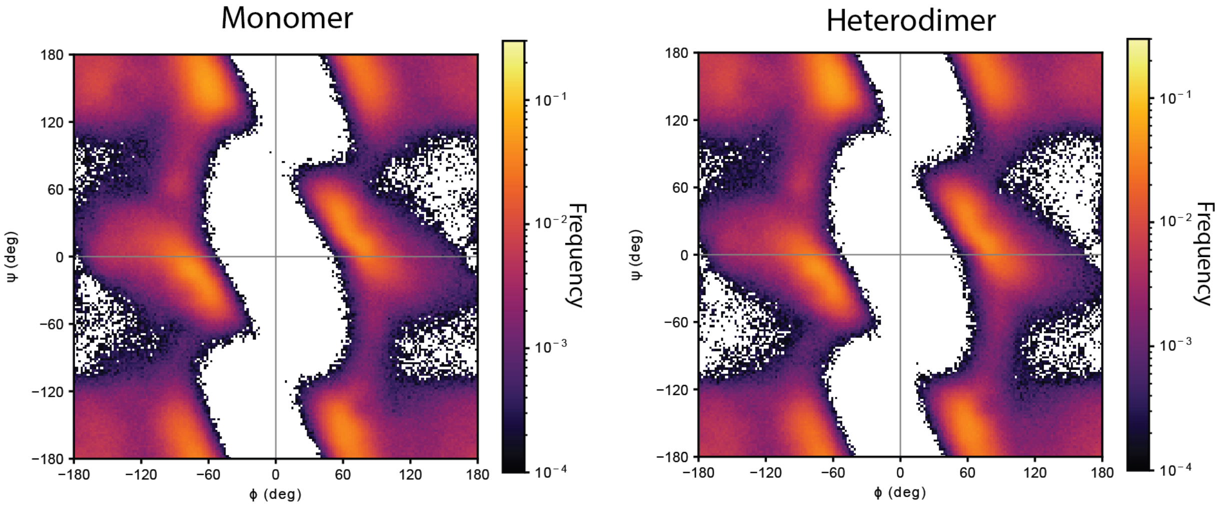


**Fig. S11. Backbone dihedral angle of hinge in FXR HingeGS.** The dihedral angles of the hinge in HingeGS backbone in the monomeric and heterodimeric states.

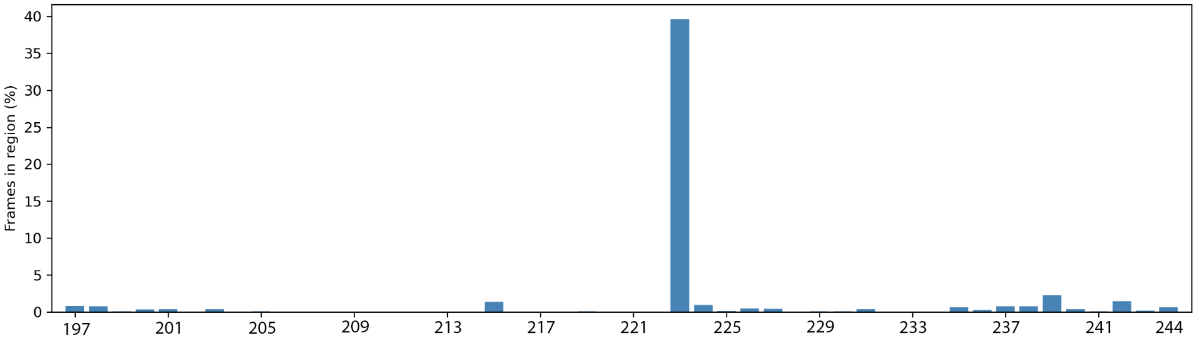


**Fig. S12. Thr223 has the highest contribution of dihedrals.** Thr223 of the monomeric FXR WT hinge has the highest number of frames in the dihedral region phi: $-150^{o}$ to $-90^{o}$ psi: $-65^{o}$ to $-130^{o}$.

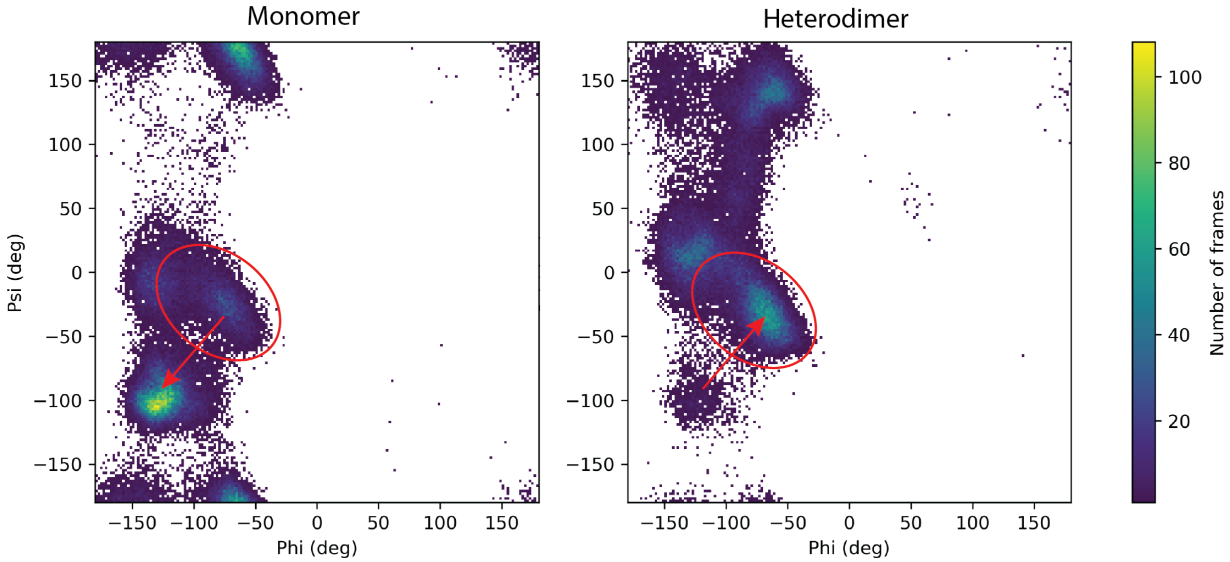


**Fig. S13. Backbone dihedrals of Thr223.** Thr223 has a high number of frames outside the alpha helical region (circled red) in the monomer. The population outside that region shifts towards the alpha helical region in heterodimer.

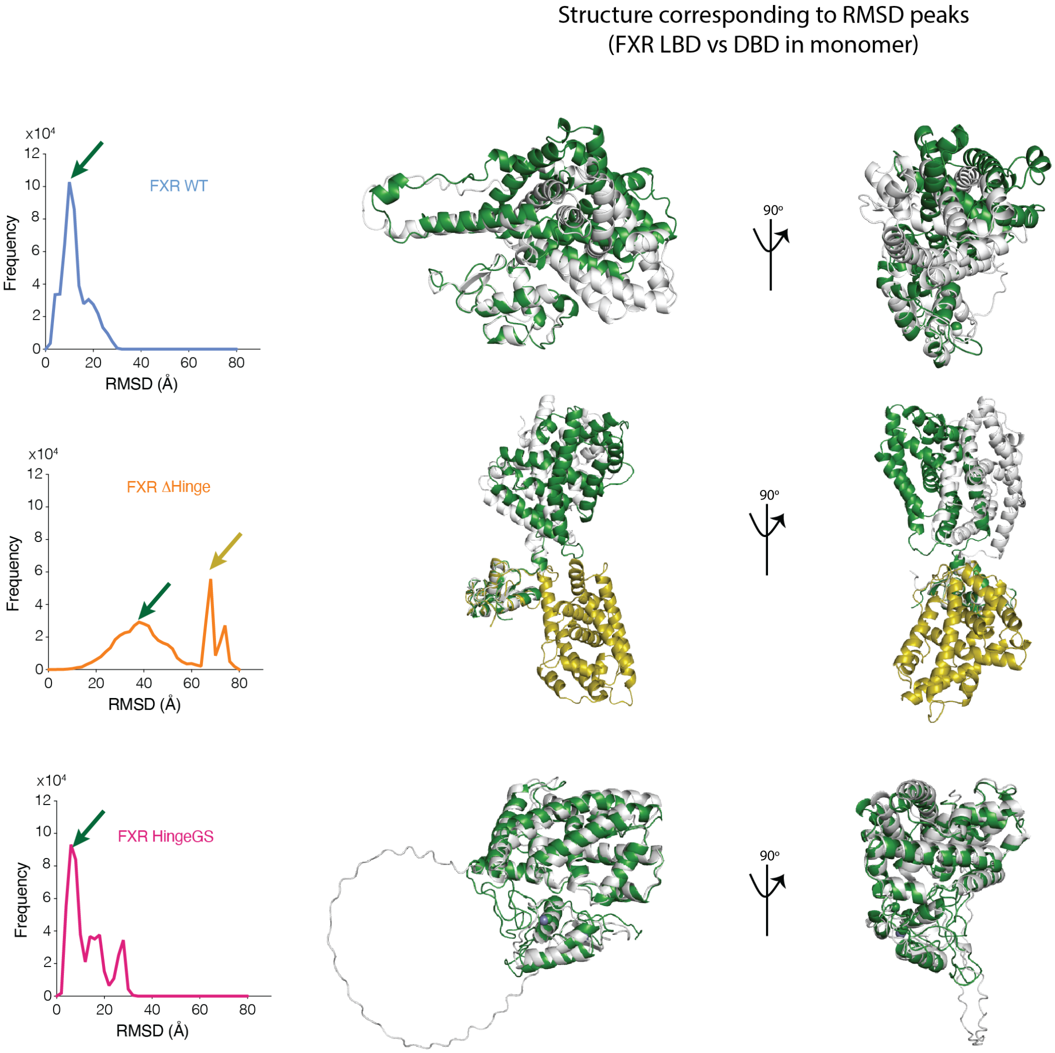


**Fig. S14. Representative structures of FXR monomers from aMD simulations.** Structures corresponding to the RMSD peaks as described in Fig. 4L. FXR monomer is visualized here with the DBD aligned to observe the movement of the LBD. The starting structure of the simulation is colored white and the structures at the peaks are colored green and yellow.

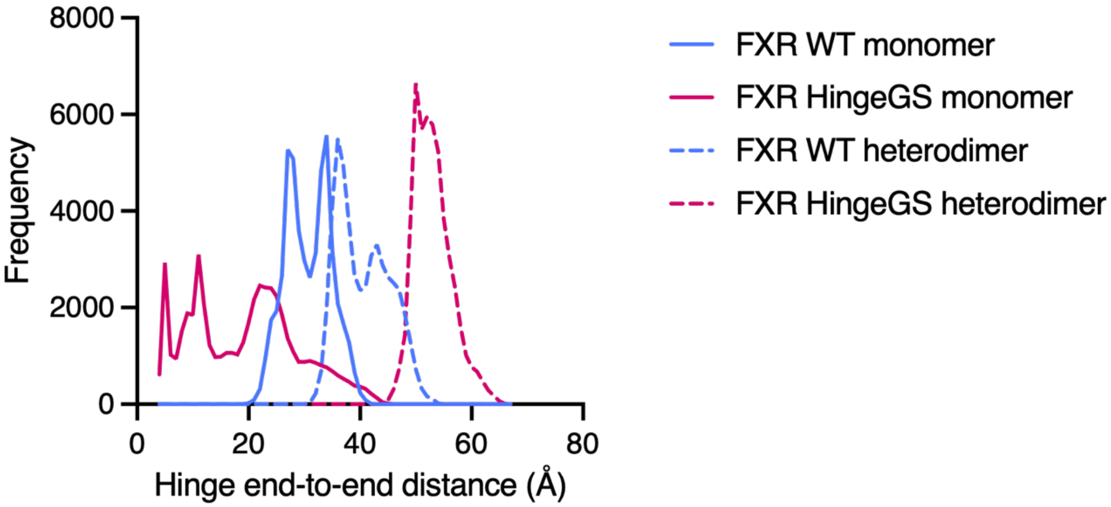


**Fig. S15. Distance between the hinge terminii.** The distance between the two ends of the hinge reveal how close the LBD and DBD approach each other. In both WT and HingeGS, the distance is shorter in the case of monomer.

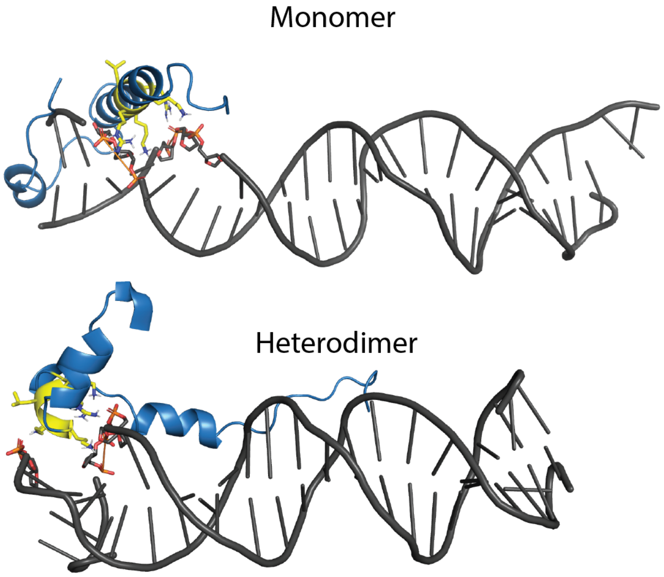


**Fig. S16. FXR WT hinge-DNA interactions.** The structures show the hinge-DNA interactions in FXR WT for both monomer and heterodimer. FXR Hinge: Blue; 210-KRLRK-214: Yellow, Interacting DNA phosphates: Orange

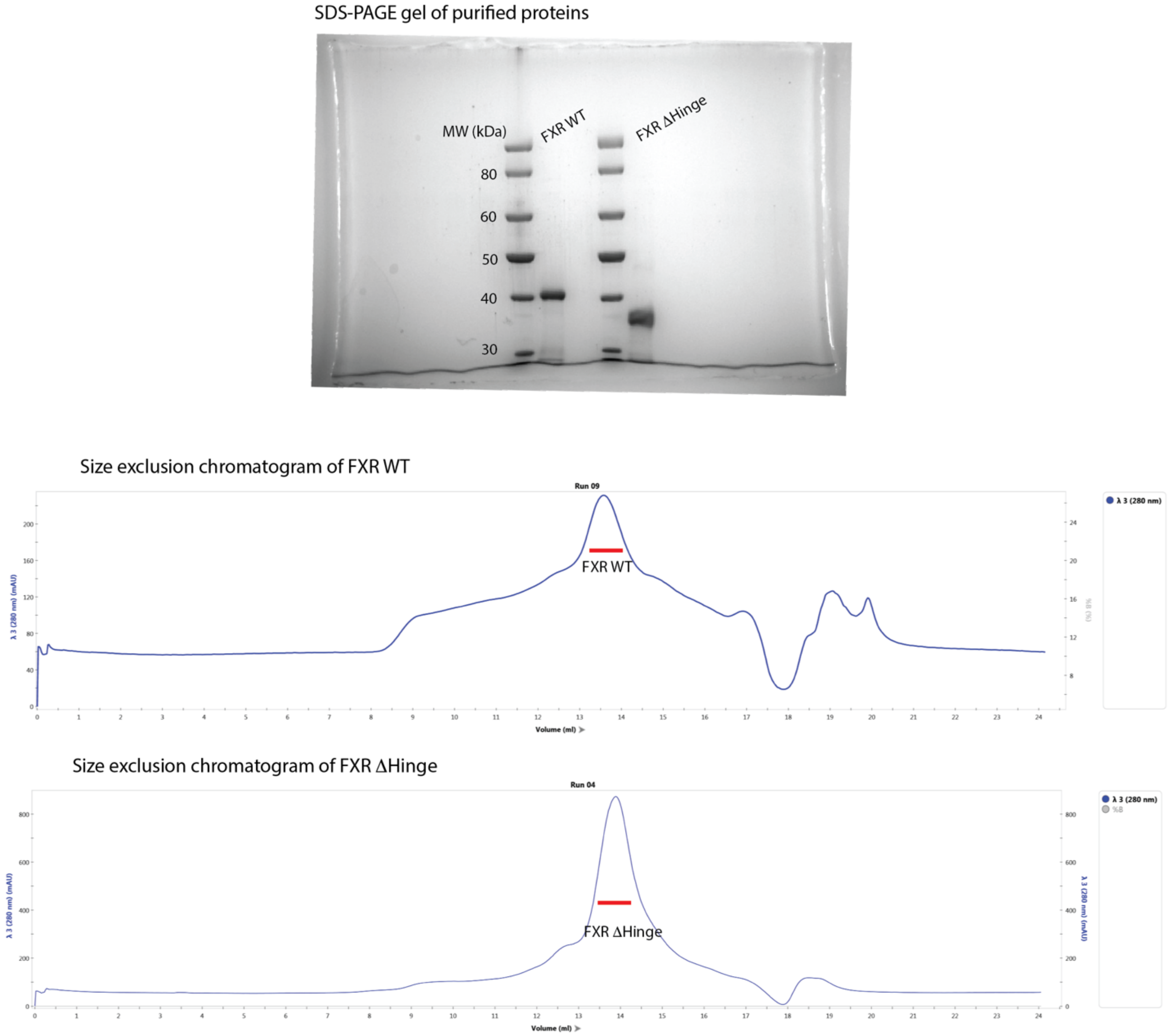


**Fig. S17. Purification of FXR WT and ΔHinge proteins.** The full-length protein except the NTD was purified. The SDS-PAGE gel with the purified proteins is shown. Expected molecular weight of FXR WT: 41.5 kDa, FXR ΔHinge: 36 kDa. The chromatograms from the size-exclusion chromatography is also shown with the traces representing absorbance at 280 nm vs retention volume.

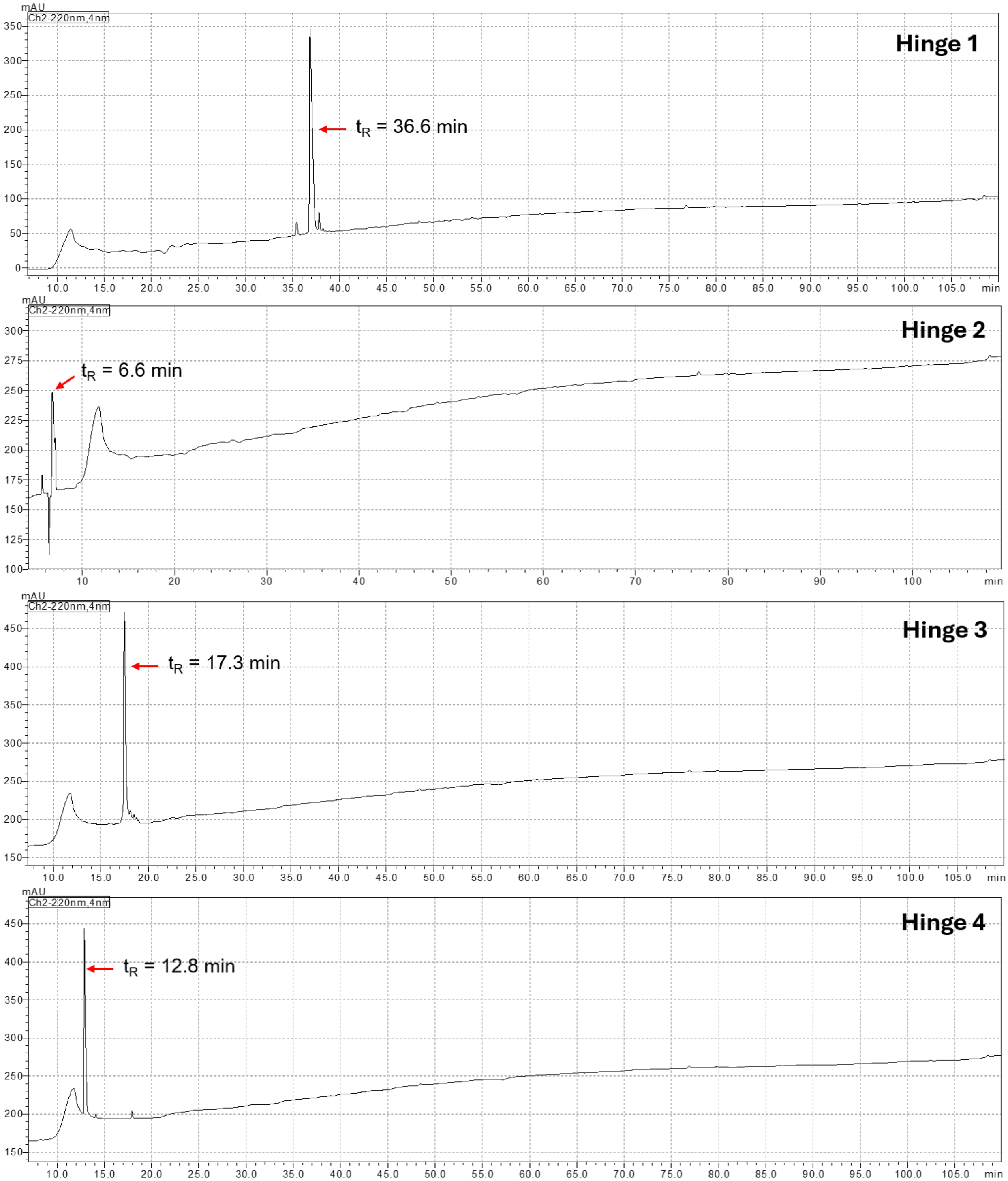


**Fig. S18. Analytical LC-MS trace of purified hinge peptides.** UV chromatograms and retention time of preparative HPLC-purified hinge peptides (marked with red arrows) at 220 nm.

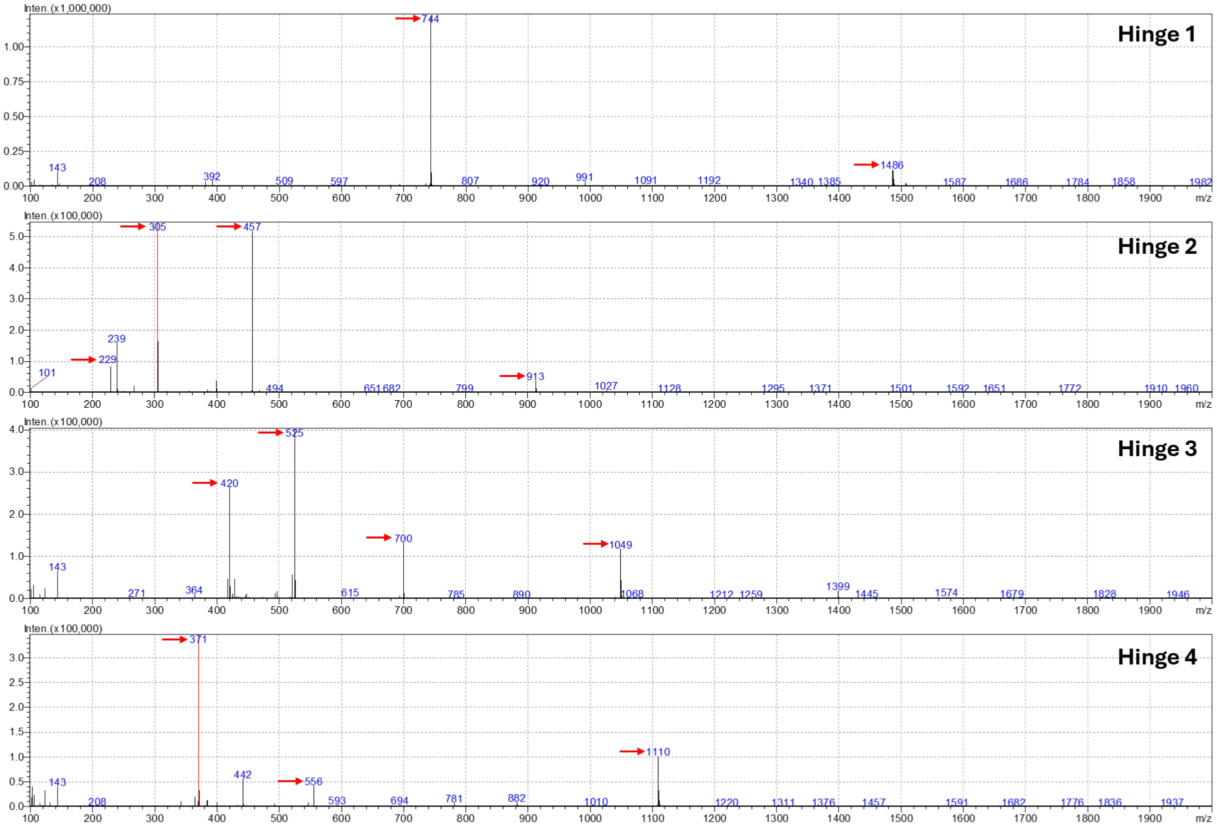



**Fig. S19. ESI-MS characterization of purified hinge peptides.** Mass spectrometry data collected from the UV trace peak for each hinge peptide (highlighted in Fig. S18) showing all the expected MS ion peaks (refer to Table S2).

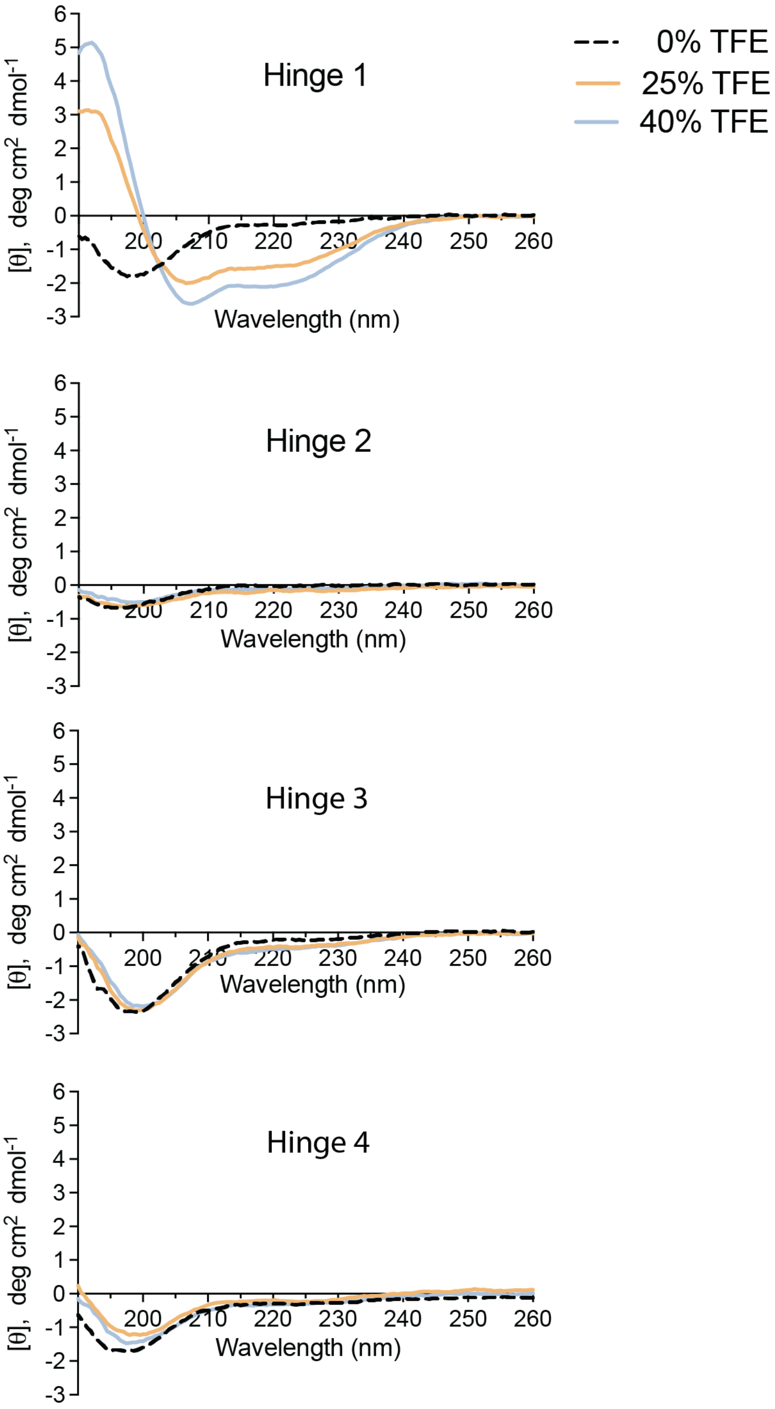


**Fig. S20. Circular dichrosim spectra of hinge peptides.** CD spectra of hinge peptides (100 μM) in 10 mM potassium phosphate buffer with increasing concentrations of trifluoroethanol (0, 25, 40 v/v %)

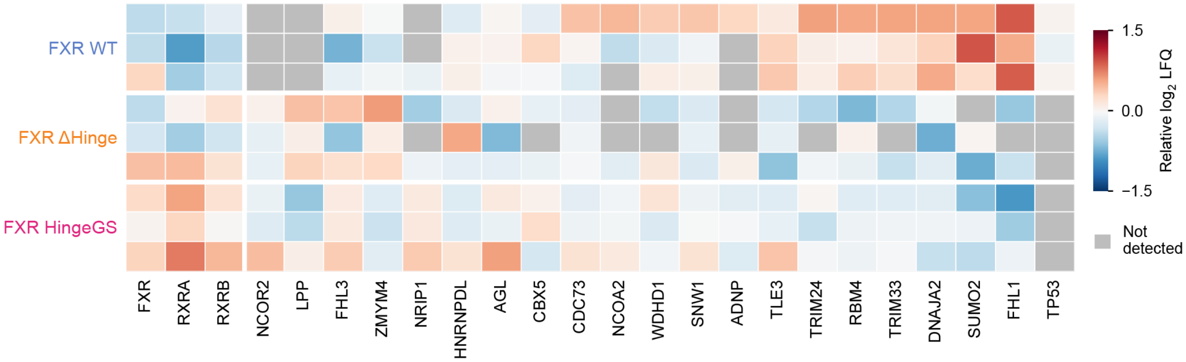


**Fig. S21. Heatmap comparing FXR interactors across mutants and replicates.** The columns represent the FXR interactors, and each row represents a unique replicate for each FXR construct. This heatmap shows how the relative LFQ intensities of each interactor differ across the FXR complexes.

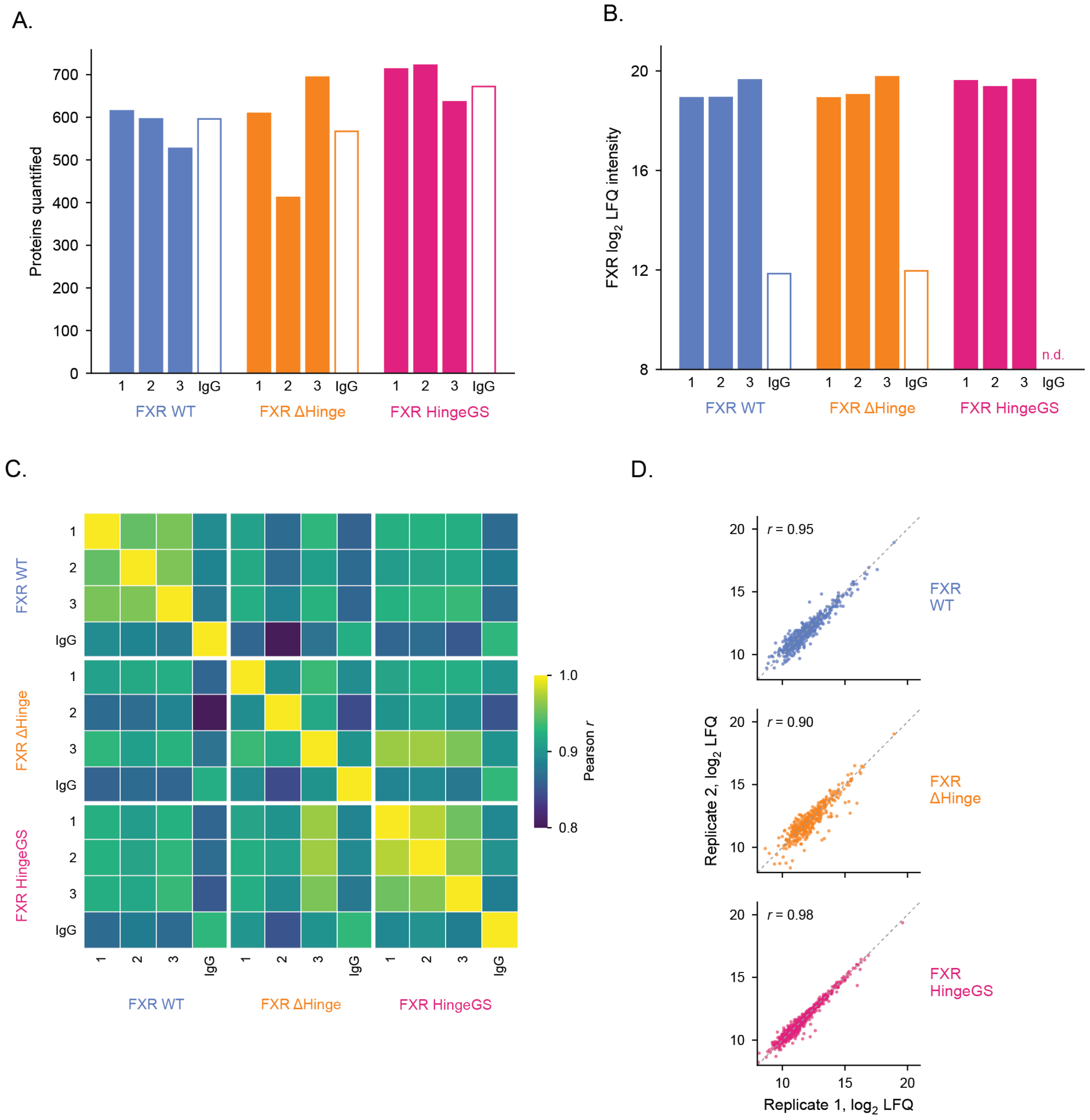



**Fig. S22. RIME dataset quality control.** A. Total number of proteins quantified across all pulldown replicates of the FXR constructs and their respective IgG isotype control B. $Log_2$ LFQ intensity of FXR bait pulled down by the FXR antibody (n.d. = not detected) C. Heatmap showing the correlation between pulldowns across replicates. Similar correlation values between replicates of a particular construct indicate reproducibility D. Correlation between $log_2$ LFQ intensities of the pulled-down proteins from two replicates.

| Construct | Template Linearization<br>(Forward Primer/Reverse Primer in 5’-3’) | Insert<br>ssDNA (5’-3’) oligo or PCR-amplified dsDNA | Alteration in amino acid sequence |
| --- | --- | --- | --- |
| FXR ΔHinge | Template: pcDNA3.1(+)-FXRα1<br>FP: TTTTATTATGGATTCATATAACAAACAGAGGATGCCTCAGGAAATA<br>RP: GATCTGGGGTGAGTTCAGTTTTCTCACATTCAGCCAACATTCCCATCT | GAGAAAACTGAACTCACCCCAGATCAACAGACTCTTCTACATTTTATTATGGATTCATATAACAAACAGAGGATG | M197-R244 was deleted |
| FXR HingeGS | Template: pcDNA3.1(+)-FXR<br>FP: GGTTCTGGAGGCTCTGAGAAAACTGAACTCACCCCAGATCA<br>RP: TGAACCGCCTCCACCACATTCAGCCAACATTCCCATCT | Two inserts were assembled simultaneously.<br>1:<br>GGTGGAGGCGGTTCAGGCGGAGGTGGCTCTGGCGGTGGCGGATCGGGAGGCGGAGGTTCAGGTGGAGGCGGCTCTGGTGGTGGAGGATCG<br>2:<br>GGTTCAGGTGGAGGCGGCTCTGGTGGTGGAGGATCGGGCGGAGGCGGTTCAGGAGGTGGAGGCTCGGGTGGCGGCGGTTCTGGAGGCTCT | M197-R244 was replaced by $(GGGGS)_9GGS$ |
| FXR ΔHinge1 | Template: pcDNA3.1(+)-FXR<br>FP:<br>TGCAAAGAGATGGGAATGTTGGCTGAATGTAAGCGACTGAGAAAAAATGTGAAGCAG<br>RP:<br>CTCTTGACACTTTCTTCGCATGTACATATCCATCACACAGTT | GATATGTACATGCGAAGAAAGTGTCAAGAGTGTCGACTAAGGAAATGCAAAGAGATGGGAATGTTGGCTGAATGT | M197-S209 was deleted |
| FXR ΔHinge2 | Template: pcDNA3.1(+)-FXR<br>FP:<br>GGCTTGTTAACTGAAATTCAGTGTAAATCTAAGCAGCATGCAGAT<br>RP:<br>AGCCAACATTCCCATCTCTT | AGGAAATGCAAAGAGATGGGAATGTTGGCTGAATGTATGTATACAGGCTTGTTAACTGAAATTCAGTGTAAATCT | K210-V216 was deleted |

| | | | |
|---|---|---|---|
| | TGCATTTCCTTAGTCGACACTC | | |
| FXR ΔHinge3 | Template: pcDNA3.1(+)-FXR<br>FP:<br>TGTAAATCTAAGCGACTGAGAAAAAATGTGCAAGTGACCTCGACAACAAAGTCATG<br>RP:<br>CAAGCCTGTATACATACATTCAGCCAACATTCCCATCTCTTT | ATGTTGGCTGAATGTATGTATACAGGCTTGTTAACTGAAATTCAGTGTAAATCTAAGCGACTGAGAAAAAATGTG | K217-R234 was deleted |
| FXR ΔHinge4 | Template: pcDNA3.1(+)-FXR<br>FP:<br>AATGAAGACAGTGAAGGTCGTGACTTGCGAGAGAAAACTGAA<br>RP:<br>ATGCTGCTTCACATTTTTTCTCAGTCGCTTAGATTTACACTG | AAGCGACTGAGAAAAAATGTGAAGCAGCATGCAGATCAGACCGTGAATGAAGACAGTGAAGGTCGTGACTTGCGA | Q235-R244 was deleted |
| FXR Hinge3-GS | Template: pcDNA3.1(+)-FXRα1<br>FP:<br>CAAGTGACCTCGACAACAAAGTCATG<br>RP:<br>CACATTTTTTCTCAGTCGCTTAGATTTACACT | CGACTGAGAAAAAATGTGGGTGGAGGCGGTTCAGGCGGAGGTGGCTCTGGCGGTGGCGGATCGGGAGGCGGACAAGTGACCTCGACA | K217-R234 was replaced with $(GGGGS)_3GGG$ |
| FXR Hinge3.1-GS | | CGACTGAGAAAAAATGTGGGTGGAGGCGGTTCAGGCGGAGGTGGCGAAGACAGTGAAGGTCGTGACTTGCGACAAGTGACCTCGACA | K217-N225 was replaced with GGGGSGGGG |
| FXR Hinge3.2-GS | | CGACTGAGAAAAAATGTGAAGCAGCATGCAGATCAGACCGTGAATTCTGGCGGTGGCGGATCGGGAGGCGGACAAGTGACCTCGACA | E226-R234 was replaced with SGGGGSGGG |
| FXR WT -pBIND(2-hybrid assay) | | | FXR fused to the N-terminal of Gal4DBD in the pBIND vector |

| | | | |
|---|---|---|---|
| | | | (obtained from GenScript, USA) |
| FXR ΔHinge (2-hybrid assay) | Template: FXR WT-pBIND<br>FP: TTTTATTATGGATTCATATAACAAACAGAGGATGCCTCAGGAAATA<br>RP: GATCTGGGGTGAGTTCAGTTTTCTCACATTCAGCCAACATTCCCATCT | GAGAAAACTGAACTCACCCCAGATCAACAGACTCTTCTACATTTTATTATGGATTCATATAACAAACAGAGGATG | M197-R244 was deleted |
| FXR HingeGS (2-hybrid assay) | Template: pBIND empty<br>FP: GTGAAATCTGGGACGTGCAGTGAATAACTAAGGCCGCTTCCCTTTAGTGAG<br>RP: AGATTCATTTTTGATCCCATTTCCGGCGATACAGTCAACTGTCTTTGACC | Template: FXR HingeGS-pcDNA3.1<br>FP: AGTTGACTGTATCGCCGGAAATGGGATCAAAAATGAATCTCATTGAACATTCC<br>RP: GAAGCGGCCTTAGTTATTCACTGCACGTCCCAGATTTCACAG | M197-R244 was replaced by $(GGGGS)_9GGS$ |
| FXR ΔHinge-pMAL (protein purification) | Template: FXR WT-pMAL<br>FP: TTTTATTATGGATTCATATAACAAACAGAGGATGCCTCAGGAAATA<br>RP: GATCTGGGGTGAGTTCAGTTTTCTCACATTCAGCCAACATTCCCATCT | GAGAAAACTGAACTCACCCCAGATCAACAGACTCTTCTACATTTTATTATGGATTCATATAACAAACAGAGGATG | M197-R244 was deleted from FXR WT(R120-Q476) |

**Table S1. Gibson cloning.** Details of template plasmid, primers used for linearization and oligonucleotides used as inserts.

| Peptides | Sequence | Mass (in Da) | Calculated MS Ion Peaks ($[M+H]^{+}$, $[M+2H]^{2+}$, $[M+3H]^{3+}$, $[M+4H]^{4+}$ and $[M+5H]^{5+}$) |
| --- | --- | --- | --- |
| Hinge 1 | H-MYTGLLTEIQCKS-NH2 | 1485.77 | 1486.77, 743.89 |
| Hinge 2 | H-KRLRKNV-NH2 | 912.13 | 913.13,457.06,305.04,229.03 |
| Hinge 3 | H-KQHADQTVNEDSEGRDLR-NH2 | 2097.17 | 2098.17, 1049.5, 700, 525.25, 420.4 |
| Hinge 4 | H-QVTSTTKSCR-NH2 | 1109.25 | 1110.25, 555.63, 370.75 |

**Table S2. Hinge 1-4 sequences.** Details of peptide sequences, molecular masses, and expected mass spectrometry peaks.

**Data S1. Biswas-FXR Hinge data.zip**

The folder contains 1. Datasheet with all raw data from all reporter assays and MD simulations analysis 2. Datasheet with RIME data 3. Data sheet with statistical analyses and significance values 4. AlphaFold3 models and 5. Confocal microscopy files
